# Sustained human-AI collaboration on complex biomedical research projects with BioGPT

**DOI:** 10.64898/2026.12.05.771581

**Authors:** Jianyu Liu, Yuhan Wang, Jinqiao Li, Liangyuan Yin, Lanqi Tang, Ming Nie, Xiangxu Ge, Honglei Wang

## Abstract

In multistage biomedical research, parallel analyses guide subsequent tasks. BioGPT (https://github.com/syr-team-co/BioGPT) provides three main workspaces. Research Workspace links dependent tasks to their inputs, execution records, and outputs in a high-resolution project map. Specialist Hub lets researchers configure and reuse agent skills and software environments. In Task Studio, researchers inspect and refine figures, code, or reports through dialogue. In a bladder cancer single-cell RNA sequencing project, we inferred copy-number changes in annotated epithelial cells, then identified coexpression programs in putatively malignant cells. On 31 held-out BixBench questions, BioGPT was noninferior in run-level accuracy to the native coding agents Claude Code and Codex CLI in model-matched comparisons, with approximately twice the median runtime. BioGPT supports sustained, traceable human-AI collaboration across successive analyses and revisions.

## Main Text

Biomedical research typically requires repeated progress across multiple stages^[1]^. A single research question may involve data preprocessing, statistical analysis, identification of cellular or molecular features, and the comparison and interpretation of different lines of evidence^[2]^. As a study develops, researchers revise hypotheses, modify analytical methods, and initiate new tasks in response to intermediate results. This process requires more than completing individual analyses: the overall research goals, dependencies between tasks, and provenance of data, code, and results must also be maintained^[3, 4, 5]^. Keeping this information consistent throughout iterative research is a central challenge for AI participation in projects that span long periods and follow parallel analytical paths.

Combining large language models with execution tools enables agents to formulate analysis plans, write code, and invoke software^[6, 7]^ in response to natural-language instructions. General-purpose coding agents support data processing and analysis-script development^[8]^, while biomedical agents such as Biomni further integrate specialized tools, databases, and software environments to broaden the range of research tasks that AI can perform^[9, 10]^. However, the ability to complete individual tasks does not directly translate into the ability to maintain a long-term project. As tasks produce results and analytical branches become interdependent, an agent must also understand what has been completed, which results remain valid, and which goals should guide the next steps^[11]^.

During extended interactions, this information is often scattered across chat histories, analysis scripts, and output files^[3]^. Long conversations must be filtered or compressed, which can make it difficult to retain research goals, the rationale for methodological choices, and links to earlier results^[12]^. Meanwhile, moving, modifying, or replacing files and rerunning tasks changes the materials on which subsequent analyses depend^[4, 13]^. Without an explicit record of project state that is independent of the conversation, researchers and agents may struggle to determine which version of a result is being used or which downstream tasks require reassessment. Sustained research collaboration therefore requires continuously updated project records that connect research goals, task execution, and analytical outputs.

Biomedical analysis also involves many decisions that depend on domain knowledge. In complex workflows, explicit intermediate steps, input requirements, and quality checks help researchers and agents develop a shared understanding of the work^[2, 4]^. The Biomni study likewise notes that complex workflows containing implicit analytical conventions can benefit from more structured procedural guidance^[9]^. Natural-language interaction can reduce operational effort, but researchers must still judge whether methods are appropriate, parameters are reasonable, and conclusions are supported by the data^[8, 14]^. To support these judgments, a system must allow researchers to inspect the data, analytical procedures, software environment, and intermediate results, confirm plans before execution, intervene during execution, and revise analyses after results become available.

We therefore introduce <u>BioGPT</u>, a human-AI collaboration system for complex biomedical research projects. BioGPT uses a high-resolution project map, Project Map HiRes, to organize research goals, stage-specific aims, tasks, and their dependencies. The map connects each task’s plan, execution records, and analytical outputs, while a project state awareness mechanism provides each Specialist with an overview of the current project and relevant changes. A Specialist combines specialized skills, tools, and an execution environment into configurable, reusable analytical capabilities. Researchers remain involved in task planning, project progress, and the evaluation of individual results. Here, we describe this collaborative architecture and its task-maintenance mechanisms, compare its single-task analytical performance with native coding agents on BixBench, and use a bladder cancer single-cell analysis project to illustrate how research can advance across multiple stages through result review and subsequent revision.

## Result 1. Overview of BioGPT

We developed BioGPT to support biomedical research with multiple stages and parallel analytical paths. The system comprises four interconnected modules: Research Workspace supports research planning and the organization of multiple tasks; Task Studio enables conversational inspection and precise refinement of individual files; Specialist Hub supports the configuration and reuse of agents’ specialized skills and execution environments; and Files centrally manages research data and analytical outputs (Fig. 1A).

**Figure 1.**
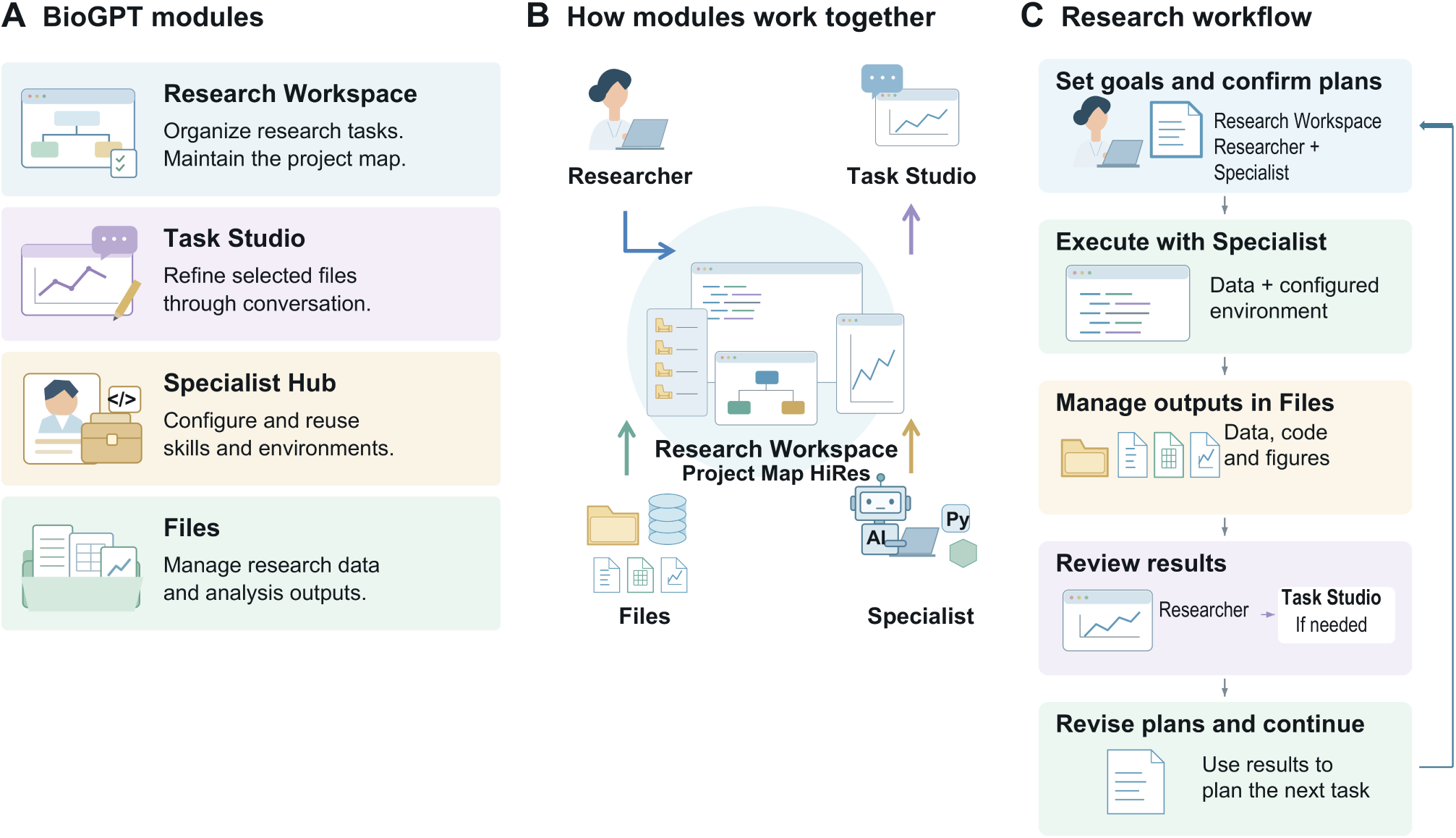
BioGPT modules and research workflow. (A) The four system modules: Research Workspace organizes tasks and maintains the project map; Task Studio enables conversational refinement of selected files; Specialist Hub supports the configuration and reuse of specialized skills and execution environments; and Files manages research data and analytical outputs. (B) Interactions between modules. Research Workspace uses Project Map HiRes to connect researchers, Specialists, research files, and tools for local refinement. (C) A typical workflow. The researcher and Specialist define goals and confirm task plans; the Specialist executes the analysis; Files manages the outputs; and the researcher reviews and, when necessary, adjusts the results in Task Studio before revising plans and initiating subsequent tasks.

Research Workspace is built around Project Map HiRes, which organizes research goals, task dependencies, and intermediate findings within a single project map, helping researchers monitor overall progress and plan subsequent analyses. Specialist provides the skills and execution environment required for analysis, while Files manages inputs, intermediate files, and results from different stages. When local adjustments are needed, researchers can use Task Studio to modify a specific figure, script, or report (Fig. 1B).

In a typical workflow, researchers first define the research goals in Research Workspace and work with a Specialist to develop and confirm task plans. The Specialist then executes the tasks using the relevant data and analysis environment, and Files manages the resulting outputs. Researchers review the results and, when necessary, refine them in Task Studio. They then revise the research plan and initiate subsequent tasks based on the intermediate findings, sustaining progress across interconnected analyses (Fig. 1C).

## Result 2. Specialist is BioGPT’s agent for research tasks

We designed Specialist to combine analytical expertise and an execution environment within a reusable agent. Each Specialist integrates role configuration, specialized Skills, execution Tools, and an isolated Docker container environment. Skills provide analytical methods and operating instructions, Tools support file access and code execution, and the container supplies the required software and dependencies^[15]^. The system provides the Specialist with a catalog of available skills and a verified summary of its software environment, with detailed information accessible on demand. This allows the Specialist to plan analyses according to the capabilities and environment actually available. In Specialist Hub, researchers can install software, configure dependencies, and add Skills through conversation, extend capabilities through supported repositories or skill links, and save configurations for reuse in later tasks (Fig. 2A). Configuration and Skill-reading mechanisms are detailed in Supplementary Methods S2 and Table S2.

**Figure 2.**
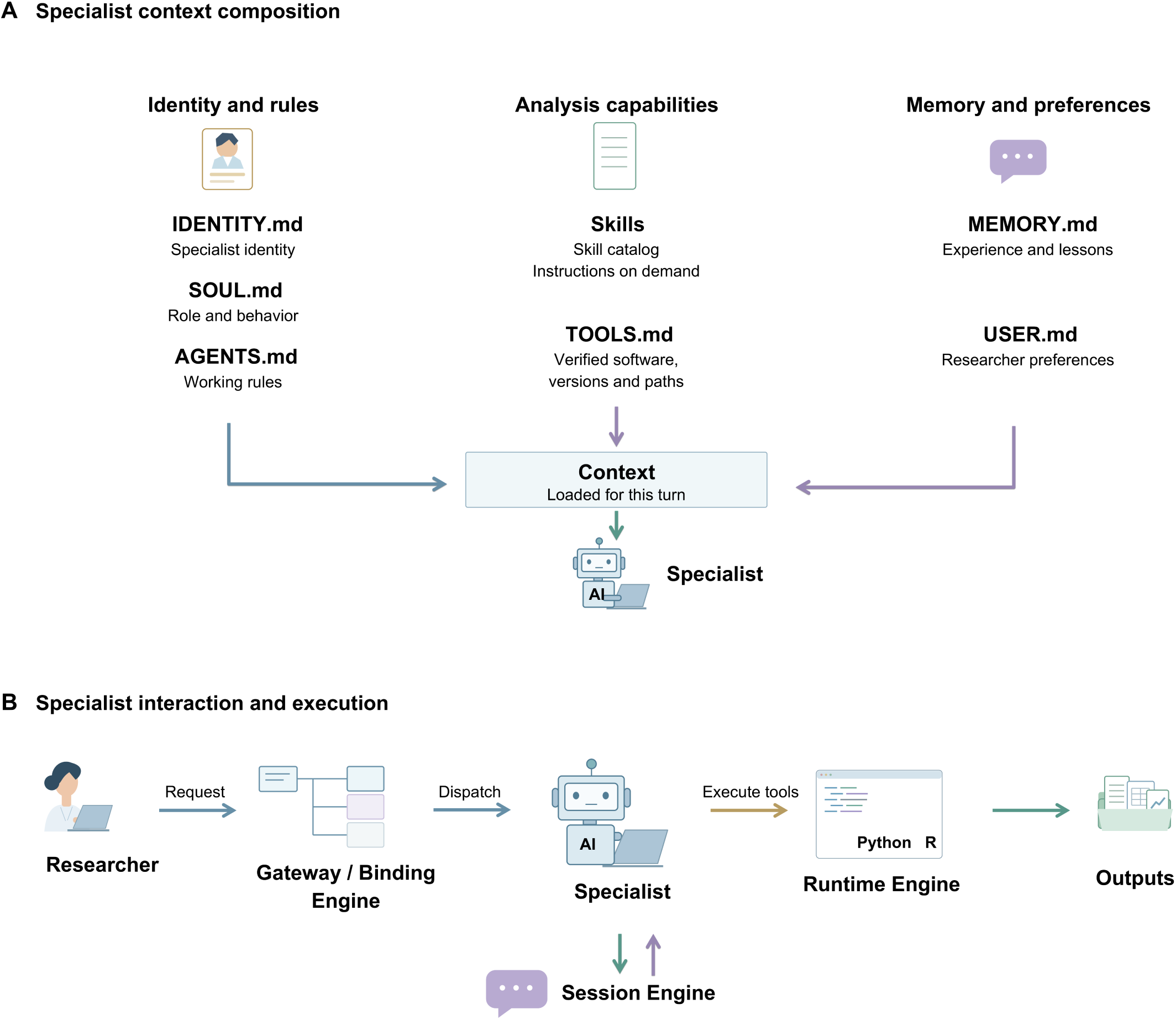
Specialist context composition and mechanisms for interaction and execution. (A) Specialist context comprises identity and working rules, analytical capabilities, memory, and researcher preferences. IDENTITY.md, SOUL.md, and AGENTS.md describe identity, role behavior, and working rules; Skills provide a catalog and operating instructions that are read on demand; TOOLS.md records verified software, versions, and paths; and MEMORY.md and USER.md store experience and researcher preferences, respectively. (B) The Gateway/Binding Engine routes researcher requests to the appropriate Specialist and session. The Session Engine maintains the session state and recovery information needed for continued interaction, while the Runtime Engine provides the environment and computational resources for tool execution, producing the corresponding analytical outputs.

In Research Workspace, Specialist is the main agent through which researchers manage projects and execute analytical tasks. Researchers discuss research goals and analysis plans with the Specialist and adjust subsequent tasks in response to intermediate findings. The Gateway/Binding Engine routes requests to the appropriate Specialist and session. The Session Engine maintains session state, execution context, and recovery information, while the Runtime Engine manages container environments and computational resources. Together, these components support continuity across multiple interactions and execution runs (Fig. 2B).

## Result 3. Research Workspace supports the organization and progression of multistage research tasks

Biological analysis often involves projects with many steps and stages^[2, 4]^. We therefore developed Research Workspace around a high-resolution project map, Project Map HiRes, which maintains structured records of the overall research goal, each Specialist’s stage-specific aims, research tasks, and their dependencies (Fig. 3A).

**Figure 3.**
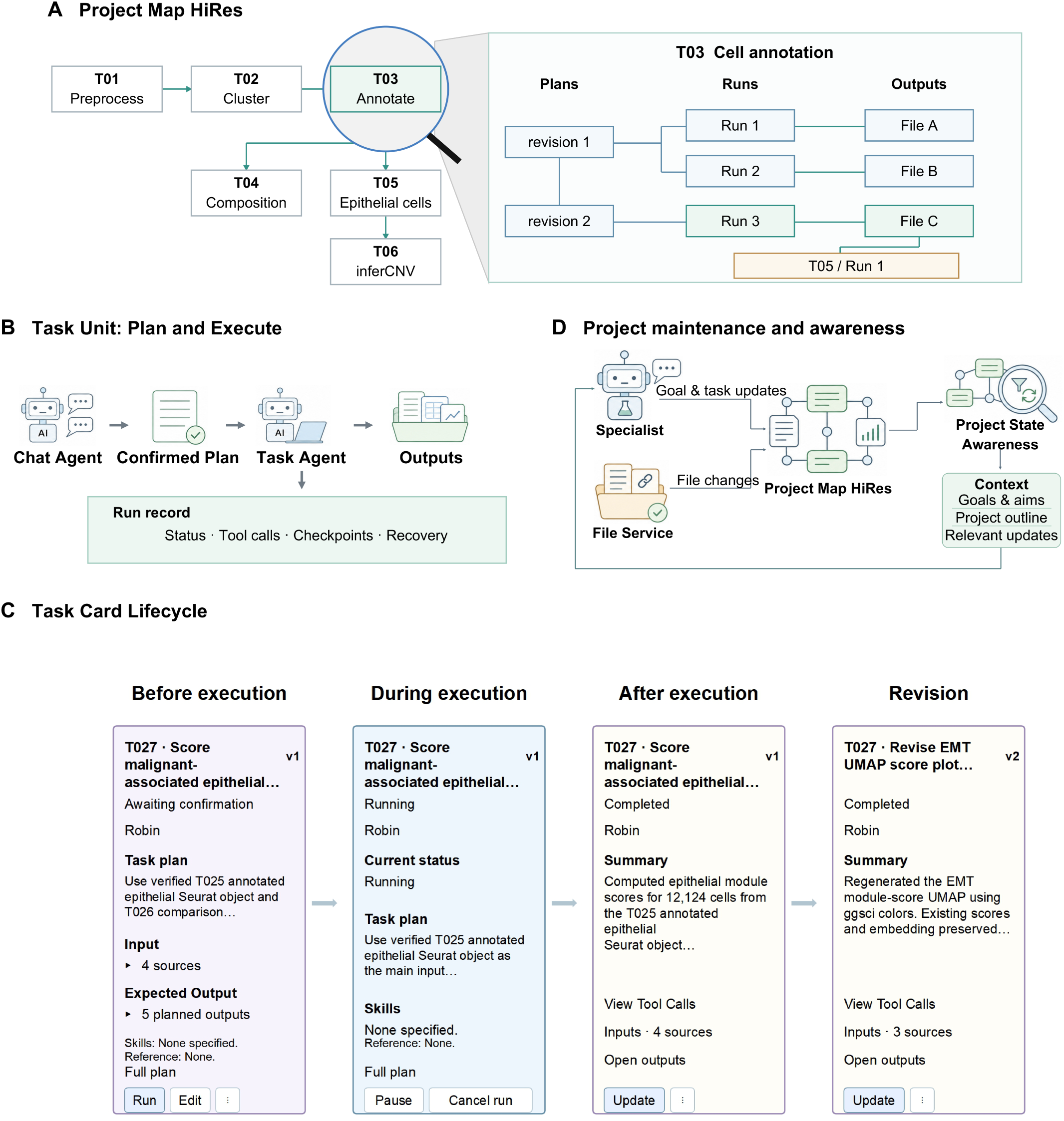
Project maps, task units, and project state awareness in Research Workspace. (A) Connections in the project map represent task dependencies. The enlarged view illustrates plan revisions, execution runs, and corresponding outputs for a single task, including how downstream tasks reference those outputs. One plan may have multiple runs; run counts do not represent plan versions. (B) A Task Unit follows a Plan and Execute structure. The Task Agent uses the confirmed Plan and inputs, retaining the relevant Specialist configuration without directly inheriting the chat history. Run records execution status, tool calls, and recovery information, and outputs are linked to actual files and result summaries. (C) The Task Card lifecycle, illustrated with T027: plan review and launch before execution, pause or cancellation during execution, result inspection after completion, and subsequent task revision. (D) Specialist task operations and file changes verified by File Service update the project map. Project State Awareness uses the current map and session cursors to select relevant changes and assemble the research goal, stage-specific aims, overview, and updates into the Specialist’s context.

A Specialist generates and maintains Project Map HiRes through ongoing interaction with the researcher. Guided by the research goals, it formulates analysis plans, creates tasks, and establishes dependencies through task inputs. The map uses Task Units as its basic task entities, represented as Task Cards in the interface. On the backend, each Task Unit follows a P&E (Plan and Execute) architecture^[8]^: Plan describes the work and inputs for the current task, and Execute performs the analysis according to that plan. A Run records execution status, tool calls, checkpoints, and recovery information (Fig. 3B). Through Task Cards, researchers can review, modify, and confirm plans before starting an analysis; pause or resume an ongoing run; and inspect outputs, review historical records, revise tasks, or rerun them after execution (Fig. 3C). The Task Agent executes the Task Unit using the same Specialist configuration but without inheriting the chat history. It works from the task plan, reducing the influence of an excessively long conversation on execution. Edition and Run rules are described in Supplementary Methods S3 and Table S3.

We developed the Project State Awareness system to help Specialists understand the project as a whole and collaborate with one another. The system comprises a project change log, the Log module, and an Observer Engine responsible for project awareness. The Log records events such as task creation, plan revisions, execution-status updates, and changes to outputs. File Service maintains file locations and their links to tasks and runs, retains historical outputs, and writes verified file changes to the Log. The Observer Engine generates a concise project Outline from Project Map HiRes and combines it with the overall research Goal and the current Specialist’s Aims to provide the background needed for continued research. A cursor for each chat session identifies changes that have not yet been delivered. The system selects changes relevant to the current Specialist and generates notifications about new results from other tasks, updated upstream analyses, or adjustments to the research plan (Fig. 3D). Implementation details are given in Supplementary Methods S4.

The project overview, research goals, and relevant change notifications together form the Specialist’s context. After reviewing the overall research framework, the Specialist can query the map for details relevant to the current question, including individual tasks, dependencies, plan versions, run records, and output files. This approach provides an overview first and retrieves details as needed, supporting sustained project-level awareness.

## Result 4. Specialist Hub and Task Studio support the reuse of analytical capabilities and precise refinement of results

Biomedical analysis requires suitable software environments, specialized skills, and practical experience^[4, 15]^. We developed Specialist Hub to help researchers configure and reuse these resources. Through conversation with a Specialist, researchers can install and manage packages, create and update Skills, and organize analytical experience into reusable skill instructions. A Specialist is configured in the Hub and then works in Research Workspace using project files, research goals, and task plans, allowing established capabilities to be reused in subsequent tasks and other projects (Fig. 4A). Configuration scope is described in Supplementary Methods S5.

**Figure 4.**
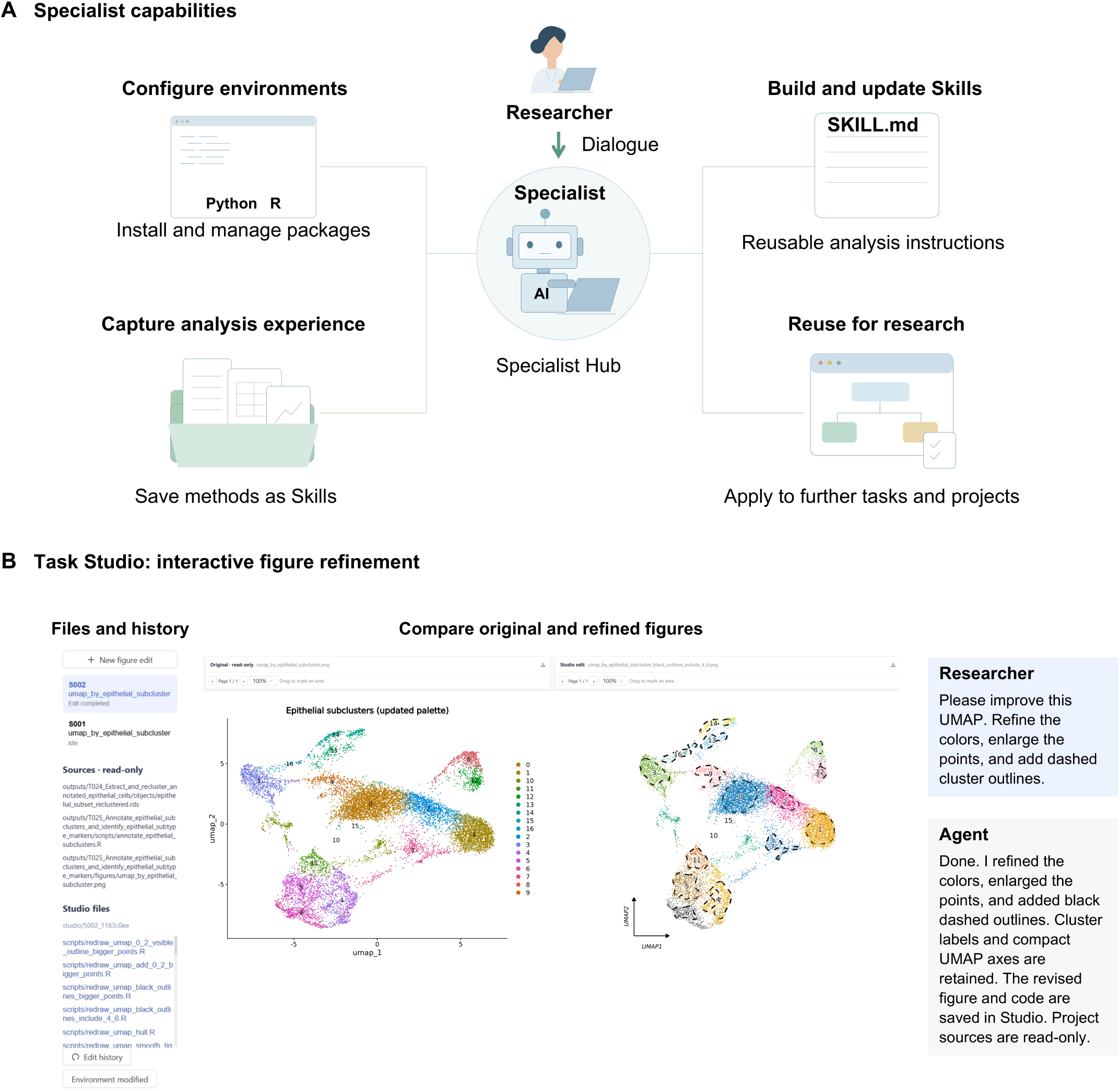
Capability configuration in Specialist Hub and interactive result refinement in Task Studio. (A) Researchers use conversation in Specialist Hub to configure software environments, create and update Skills, and organize analytical experience into reusable instructions for later tasks and other projects. (B) An example of UMAP figure refinement using actual analytical outputs.

Task Studio provides a separate interactive workspace for results that require individual inspection or refinement. It uses the same model route as Research Workspace but runs in a separate isolated container in which project data are mounted read-only. Researchers can request changes to selected data or figures using the associated code and analysis records, then inspect and refine the results iteratively. Modified outputs are saved separately in the Studio folder for researcher review before being adopted in subsequent project analyses (Fig. 4B).

## Result 5. Benchmark evaluation on general biomedical tasks

To assess how well BioGPT completes individual analysis tasks, we compared it with the native coding agents Claude Code and Codex CLI on a held-out set of BixBench^[16]^ in two matched-model pairs. The set comprised 31 questions from nine data capsules, and each question was run three times independently in each arm, giving 372 runs (Supplementary Methods S6). Run-level accuracy was 41.9% (39/93) for Claude Code and 43.0% (40/93) for BioGPT with the same model, and 37.6% (35/93) for Codex CLI and 35.5% (33/93) for BioGPT with the same model (Fig. 5A). By majority vote over three repetitions, 13, 14, 12 and 11 of 31 questions were answered correctly. A committed answer was returned in 97.8–100% of runs. Three BioGPT runs ended on a failed model request, and all 183 completed BioGPT runs passed delivery verification.

**Figure 5.**
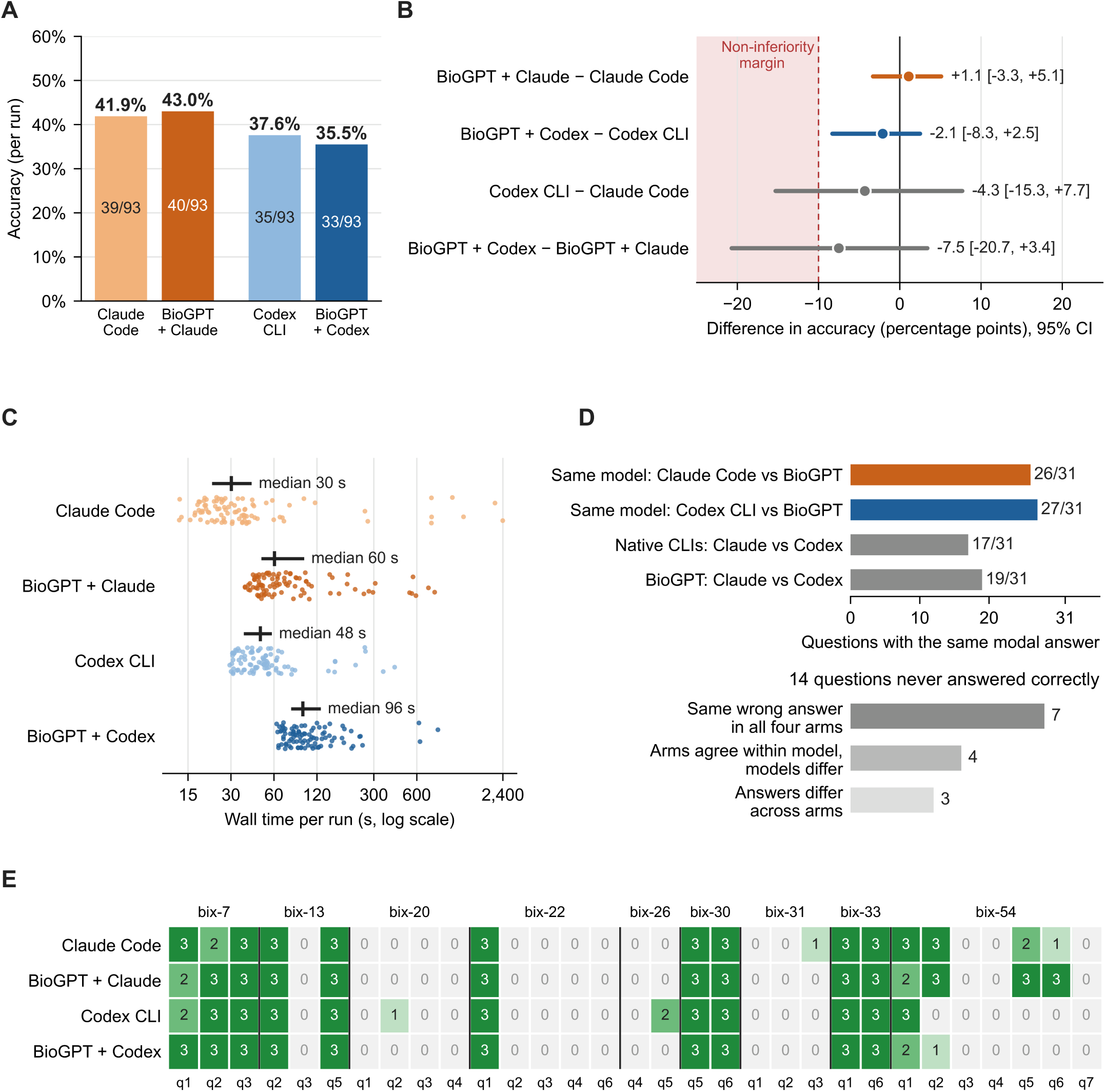
BioGPT is non-inferior to native coding agents on single BixBench analysis tasks. (A) Run-level accuracy of the four arms on the held-out set (31 questions × 3 repetitions, 93 runs per arm); numbers inside bars are correct runs over runs. (B) Differences in run-level accuracy with 95% confidence intervals from a capsule-cluster bootstrap (10,000 resamples); the dashed line marks the non-inferiority margin of −10 percentage points. (C) Wall time of every run on a logarithmic scale; black bars show the interquartile range and ticks the median. (D) Top, number of questions (of 31) on which two arms gave the same modal answer; bottom, the 14 questions that no arm answered correctly in any repetition, by agreement pattern. (E) Number of correct repetitions (0–3) for each of the 31 questions (columns, grouped by capsule) in each arm (rows). Evaluation settings are given in Supplementary Methods S6 and additional analyses in Fig. S4.

The difference between BioGPT and the native agent running the same model was +1.1 percentage points (95% CI −3.3 to +5.1) for the Claude pair and −2.1 percentage points (95% CI −8.3 to +2.5) for the Codex pair. Both lower bounds lay above the prespecified margin of −10 percentage points, so BioGPT was non-inferior in both pairs; neither interval excluded zero (Fig. 5B). The two models did not differ detectably either: the difference was −4.3 percentage points (95% CI −15.3 to +7.7) between the native agents and −7.5 percentage points (95% CI −20.7 to +3.4) between the two BioGPT arms.

BioGPT took longer per task. Median wall time was 30.2 s (IQR 22.1–41.9) for Claude Code against 60.5 s (49.0–97.7) for BioGPT with Claude, and 48.2 s (36.9–58.0) for Codex CLI against 95.6 s (79.1–127.8) for BioGPT with Codex, about twice the native time in both pairs (Fig. 5C). On matched runs, BioGPT processed a median of 2.1–2.5 times the input tokens and 2.3–2.8 times the output tokens of the native agent. For the Claude pair this corresponds to a median list-price cost of US$0.26 against US$0.07 per run (Fig. S4B).

Outcomes followed the model and the question rather than the framework. BioGPT and the native agent running the same model gave the same modal answer on 26 of 31 questions (Claude) and 27 of 31 questions (Codex), whereas the two models agreed on 17 of 31 questions between the native agents and on 19 of 31 between the BioGPT arms (Fig. 5D). The number of correct repetitions was identical in all four arms for 22 of 31 questions (Fig. 5E). Fourteen questions were never answered correctly by any arm. On seven of them all four arms converged on the same incorrect answer, and on four more the two arms of each model agreed with each other (Fig. 5D). Accuracy on multiple-choice questions was 59–64% in every arm against a chance level of 25%, and accuracy on numeric questions was 26–31% with Claude and 17–19% with Codex (Fig. S4A). BioGPT returned an identical answer in all three repetitions for 23 and 22 questions, against 18 and 19 for the native agents, with fewer questions answered inconsistently and more answered incorrectly in the same way (Fig. S4C). Accuracy varied far more between capsules within an analysis category than between arms (Fig. S4D).

This evaluation has limitations. It covers 31 questions from nine capsules, uses an answer format without a refusal option and without open-answer grading, and was run on a development build of BioGPT. Analyses other than the accuracy differences are descriptive. In addition, blinded expert review of analysis quality^[14, 17]^ and replay of archived code in clean environments to test reproducibility^[5, 13]^ have not been conducted.

## Result 6. BioGPT supports sustained progress in real biomedical research projects

To examine BioGPT’s application to a real research project, we selected a bladder cancer single-cell RNA sequencing study. The researcher and Specialist jointly defined research goals, reviewed analysis plans, and used linked tasks to advance data processing, result inspection, and subsequent analyses (Fig. 6A,B). The project included tissue samples from the tumor center (TC), locations 5, 10, and 50 mm from the center, and a lymph-node-related sample (L). All distances were referenced to TC, and distal samples were not assumed to represent normal tissue (Fig. 6C).

**Figure 6.**
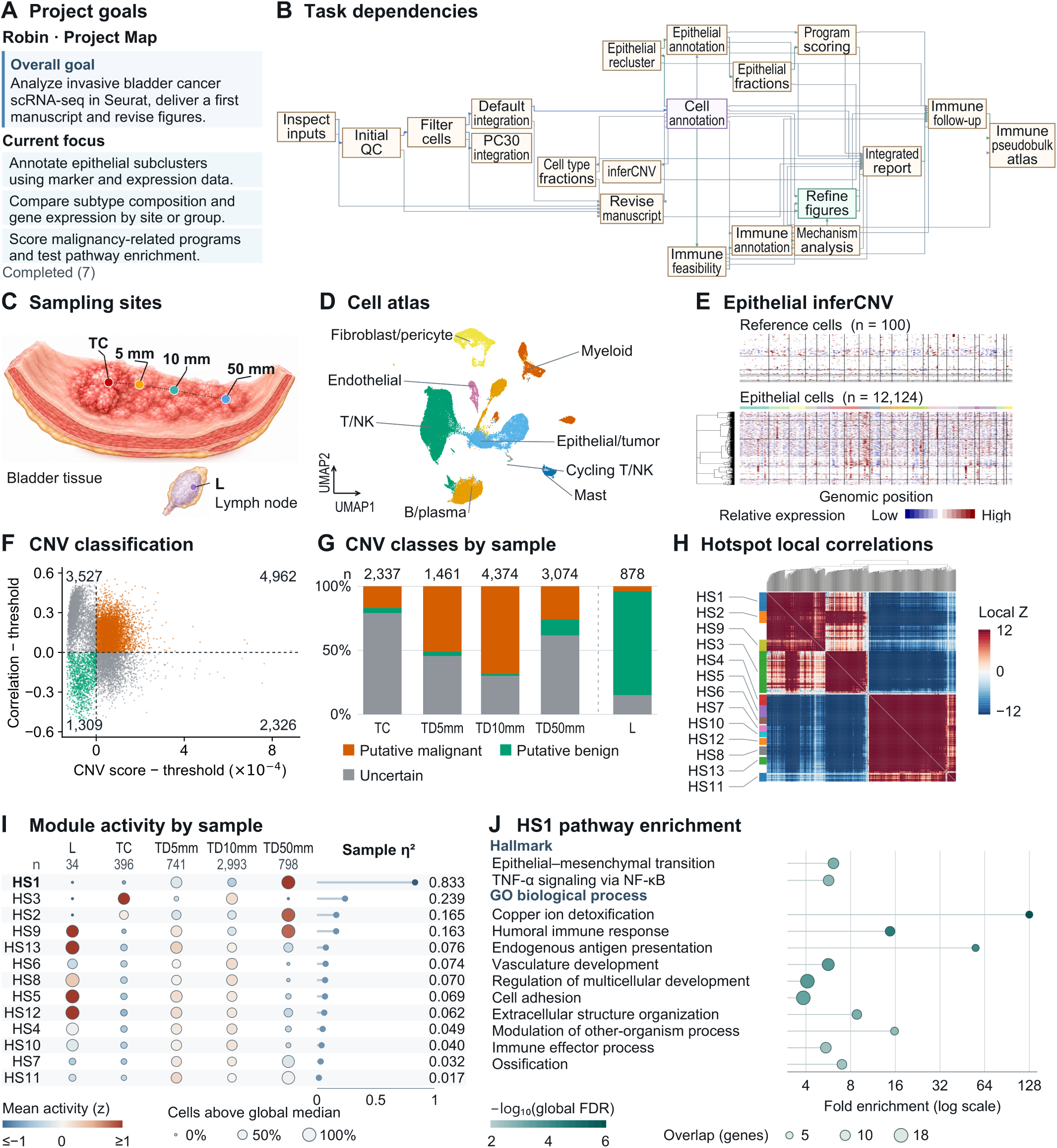
Sustained progression and analytical results of a bladder cancer single-cell research project. (A) Project goals and stage-specific aims. (B) Research tasks and their dependencies. (C) Sampling schematic: TC denotes the tumor center; TD5mm, TD10mm, and TD50mm denote locations 5, 10, and 50 mm from TC; and L denotes a lymph-node-related sample. (D) Global UMAP colored by major cell-type annotations. (E) inferCNV heatmap of epithelial-origin and reference cells. (F) Classification of putative malignant, putative benign, and uncertain cells using CNV scores and template correlations; sample-specific plots are provided in Fig. S1. (G) CNV-class composition of each sample. (H) Local correlation heatmap of Hotspot coexpression modules. (I) Mean standardized module scores across samples and the proportion of score variance associated with sample grouping, η². (J) Representative enrichment results for HS1; point size indicates the number of overlapping genes and color indicates −log₁₀(FDR).

After quality control, the project retained 57,187 cells, initially annotated into eight major cell groups, including 12,124 candidate epithelial-origin cells (Fig. 6D). Building on the initial annotations, inferCNV assessment was extended to the full epithelial-origin population^[18]^. Cells were classified exploratorily using both the magnitude of CNV deviation and its correlation with the sample-specific abnormal CNV pattern (Fig. 6E,F; Fig. S1). This yielded 4,962 putative malignant cells, 1,309 putative benign cells, and 5,853 uncertain cells, representing 40.93%, 10.80%, and 48.28% of the candidate epithelial-origin population, respectively. The proportions of putative malignant cells differed across sampling locations: 16.94% in TC, 50.72% in TD5mm, 68.43% in TD10mm, and 25.96% in TD50mm, without a monotonic decline with distance (Fig. 6G). These classifications were based on RNA-inferred CNV and do not replace histopathological or DNA-based determination of malignancy^[19]^. Processing and classification parameters are provided in Supplementary Methods S7–S8 and Tables S5–S7.

To characterize tumor cell states ^[20, 21]^, we applied Hotspot ^[22]^ to all 4,962 putatively malignant epithelial cells and identified 13 coexpression modules comprising 416 genes (Fig. 6H). Figure S2 shows cell-level scores for each module on a common UMAP embedding. Of the 13 modules, HS1 showed the strongest association with sample grouping (η² = 0.833) and the highest mean standardized score in TD50mm, without a monotonic relationship with distance (Fig. 6I). HS1 contained metallothionein and extracellular-matrix-related genes, and enrichment analysis suggested expression signatures associated with metal-ion responses, EMT, and TNFα/NF-κB signaling (Fig. 6J). These findings provide candidate directions for subsequent validation. Supplementary Methods S9–S10 describe module discovery, scoring, and enrichment. Figure S3 shows the sensitivity of the modules to parameter choices.

This case illustrates how BioGPT can preserve existing tasks, results, and provenance links while extending a study from cell-atlas construction to population-wide CNV assessment, expression-program discovery, and functional interpretation. Researchers can use the resulting evidence to continue refining the analysis.

## Discussion

BioGPT’s central contribution is to support sustained collaboration between researchers and AI on long-term, multistage research projects. By organizing research goals, tasks, and dependencies in Project Map, the system maintains research state in a queryable, updatable structure that provides context across analytical stages.

Explicit task plans, run records, and file provenance links allow researchers to inspect intermediate steps, revise existing tasks, and trace how results were produced, supporting research continuity, robustness, and reproducibility^[4, 13]^. Researchers can oversee the overall direction in Research Workspace and precisely refine individual outputs in Task Studio. Specialist also organizes specialized skills and execution environments into configurable, reusable analytical units that can be applied across tasks and projects. Sharing these units can reduce repeated configuration and the effort required to accumulate analytical experience. These features indicate BioGPT’s potential to assist complex research and improve research efficiency.

BioGPT nevertheless requires researchers to possess relevant expertise^[2, 8]^. Its interactive features allow researchers to participate in analysis, but defining research goals, selecting methods, reviewing task plans, and interpreting results still depend on domain judgment^[14]^. Clear execution records do not guarantee that methods or conclusions are correct^[8, 17]^, and system-generated results require expert review. In the single-task BixBench evaluation, BioGPT matched the accuracy of the native agents running the same models while taking about twice the time and two to three times the tokens. Project-level organization therefore did not improve accuracy on individual tasks; its overhead has to be offset by benefits in long-running projects, which this study did not evaluate in a controlled comparison. Software installation and Skills configuration in Specialist Hub also present technical barriers: researchers must assess the trustworthiness of installation sources, the suitability of packages for a task, and compatibility between dependencies and versions^[15]^. The scope and quality of supported analyses are also constrained by the available Skills, software environments, model capabilities, and input data quality. The current system is therefore better suited to researchers with some analytical experience, and further work is needed to make it more accessible to beginners.

Future development will provide more validated Specialists for common biomedical analyses, accompanied by clear descriptions of their scope, environments, and example tasks to help researchers select appropriate capabilities. We will also develop the community for exchanging and sharing Specialists and Skills, using version management, provenance records, and user feedback to support the accumulation and reuse of analytical experience^[3]^. Skills development will place greater emphasis on input requirements, key steps, quality checks, and result interpretation, translating specialist experience into instructions that researchers can readily understand and review. The platform will also improve guidance for environment configuration and dependency checking to reduce installation and maintenance effort. More systematic evaluations of long-term projects will be needed to determine whether these improvements reduce researchers’ operational burden and improve the stability and reproducibility of complex research workflows.

## Materials and Methods

The following summarizes implementation and analysis methods; detailed procedures, parameters, and sources are provided in the separate Supplementary Materials.

### System implementation and research records

BioGPT integrates Specialists, Research Workspace, Files, and Task Studio in a shared research environment. For projects activated under MapCore, PostgreSQL stores project goals, tasks, plan revisions, runs, artifact identities, and changes; large datasets and analysis files remain on the filesystem. Stable identifiers link these objects, and task cards and network views read the same project model. Implementation and version details are provided in Supplementary Methods S1 and Table S1.

### Specialist configuration and execution

Each Specialist combines role and working instructions, Skills, Tools, and a Docker execution environment^[15]^. The system loads configuration from the bound instance and provides a catalog of skill names, purposes, and locations; detailed instructions are read on demand. TOOLS.md contains verified environment descriptions, updated using records of software changes. The Gateway/Binding Engine binds requests to projects, Specialists, and sessions; the Session Engine maintains interaction state; and the Runtime Engine executes confirmed tasks. Configuration sources and responsibilities are described in Supplementary Methods S2 and Table S2.

### Task planning and project state awareness

A Task Unit comprises basic information, a Task Plan, Runs, and results. Researchers can review or edit plans. At launch, the confirmed plan, inputs, and output scope are frozen for a Task Agent using the same Specialist configuration without directly inheriting Chat history. Retries and delivery editions are recorded separately. Project State Awareness constructs a compact outline from committed project state and selects relevant changes using a cursor keyed by project, Chat session, and context generation. Context retention and delivery acknowledgement are committed together. Full plans, dependencies, and runs are queried on demand. Context selection is implemented in code without an additional LLM summarization request (Supplementary Methods S3–S4; Table S3).

### File maintenance and interactive revision

The File Service verifies actual filesystem state before and after managed operations and maintains artifact identities, current locations, and producing runs. External changes are detected through watching and subsequent verification; externally moved files whose destinations cannot be established are marked unavailable rather than assigned guessed locations. Verified changes enter the Project Change Log. Separate runs and recoverable publication preserve provenance, but do not guarantee backups of every arbitrary external overwrite. Specialist Hub supports capability configuration, whereas Task Studio saves local edits separately for researcher review (Supplementary Methods S4–S5).

### Evaluation on general biomedical tasks

We evaluated single-task analytical performance on <u>BixBench</u>^[16]^. We used the questions and accompanying data from the official <u>Hugging Face dataset</u> (revision f8cc3bd). A held-out set of 31 questions from nine analysis capsules was frozen on 13 November 2026, before any scored run; the question set, prompts, model and CLI versions, time limit, and scoring rules were fixed before testing began^[17, 23]^. Capsules used during system development were excluded, as were six questions whose reference answer could not be located in the outputs of the executed reference notebook and one capsule in which five of six reference answers could not be located. Reference notebooks were withheld from all systems. Eighteen questions required a numeric answer and were scored correct when the answer fell inside the reference interval. Thirteen questions were presented as four-option multiple-choice items, consisting of the reference answer and three distractors in a fixed, question-specific order, and were scored correct when the selected option matched the reference answer. Every system had to commit to an answer; refusals and missing answers were scored incorrect. Scoring was automated.

Four arms formed two matched-model pairs: Claude Code (CLI 2.1.287, claude-opus-5-5) and BioGPT using the same model through its Claude Code provider; and Codex CLI (0.172.0, gpt-6.1-sol) and BioGPT using the same model through its Codex provider. Default reasoning-effort settings were used throughout. All arms received the same core task prompt, the same input files and the same pinned analysis container image, with a wall-time limit of 2,400 s per run. BioGPT ran in an isolated deployment with its source-first execution profile: each question was submitted as one Task whose plan declared the input directory and the required outputs, the plan was confirmed automatically, and delivered files were checked for integrity and declared format without model-based review. Each question was run three times per arm, each time in a fresh project (31 × 4 × 3 = 372 runs, 27–28 November 2026). Failed model requests were not retried and counted as incorrect. Input files were verified unchanged after every run.

The primary outcome was run-level accuracy. Differences between arms were estimated with a capsule-cluster bootstrap (capsules resampled with replacement, 10,000 resamples) and are reported with percentile 95% confidence intervals. BioGPT was considered non-inferior to the native agent running the same model when the lower confidence bound of the difference exceeded −10 percentage points, the margin fixed in the evaluation design before this round. Question-level accuracy by majority vote (at least two of three repetitions correct), wall time from task submission to terminal state, and all secondary analyses are descriptive. Answer agreement between two arms was the number of questions with the same modal answer across repetitions, with numeric answers compared at three significant digits. Token usage was taken from the usage records of each CLI and from BioGPT’s performance traces, which were available for 64 (Claude) and 63 (Codex) of 93 BioGPT runs; comparisons used the matched question-and-repetition cells. Cost for the Claude pair was expressed at list price (US$ per million tokens: input 4, cache write 8, cache read 0.2, output 20). Further details are given in Supplementary Methods S6.

### Bladder cancer single-cell data processing

Specimens for the bladder cancer case study were provided by the Cancer Hospital of Harbin Medical University (Harbin, China). Each patient who contributed specimens gave informed consent to participate in the study. Analysis began with five expression matrices labeled TC, TD5mm, TD10mm, TD50mm, and L; distances are referenced to TC. Seurat was used^[24]^ for sample-wise quality control, LogNormalize normalization, selection of 2,000 variable genes, and RPCA integration, with UMAP visualization^[25]^. Initial cell types were assigned using marker genes^[2]^, and candidate epithelial-origin cells were reclustered and annotated. Quality-control thresholds, retained cell counts, and key parameters are given in Supplementary Methods S7 and Tables S5–S6. Patient–specimen–library linkage remains unverified.

### CNV inference and candidate cell classification

inferCNV was run^[18]^ on all 12,124 candidate epithelial-origin cells and 100 non-epithelial reference cells. Mean squared deviation from baseline 1 was calculated from the denoised matrix, and sample-specific CNV templates were constructed from high-deviation observation cells. Template members were evaluated against leave-one-out templates. The 95th percentiles of reference-cell deviation scores and template correlations defined the respective thresholds. Cells above both thresholds were classified as putatively malignant, those below both as putatively benign, and all others as uncertain. Combinations of the 90th, 95th, and 99th percentiles were examined for sensitivity. Sample-specific classification plots are shown in Fig. S1; parameters, template construction, and limitations are detailed in Supplementary Methods S8 and Table S7; these labels do not replace pathology or DNA evidence^[19]^.

### Expression programs and functional analysis

We used Hotspot ^[22]^ to build a neighborhood graph in expression space for 4,962 putatively malignant epithelial cells and to group locally correlated genes into coexpression modules. We mapped native module scores onto the same UMAP embedding (Supplementary Methods S9, Fig. S2) and assessed sensitivity to the number of principal components and neighbors (Fig. S3). We standardized module scores across all cells before calculating sample means. η² denotes the fraction of cell-score variance associated with sample grouping. We tested frozen MSigDB Hallmark ^[26]^ and GO Biological Process ^[27]^ gene sets using one-sided hypergeometric tests with the tested, mappable genes as background. We applied BH correction across all modules and both libraries ^[28]^ (Supplementary Methods S10, Tables S8–S9).

### Statistical interpretation and availability

Sampling-site comparisons in the bladder case are descriptive. Cells from one individual are not treated as independent patient replicates, and these analyses do not establish a continuous spatial gradient or causal relationship. Table S9 links analysis code, parameters, software records, and outputs. The BioGPT source code and installation instructions are publicly available at https://github.com/syr-team-co/BioGPT. To request the de-identified bladder cancer single-cell RNA sequencing data, email the corresponding author at.

## Supplementary Materials

The separate BioGPT Supplementary Materials contain Supplementary Methods S1–S10, Figs. S1–S4, Tables S1–S9, and references. Reference numbering is shared with the main text.

## References

1. Ghareeb A. E., Chang B., Mitchener L. et al. A multi-agent system for automating scientific discovery. Nature 655, 497–505 (2026). 10.1038/s41586-026-10652-y

2. Heumos L., Schaar A. C., Lance C. et al. Best practices for single-cell analysis across modalities. Nature Reviews Genetics 24, 550–572 (2023). 10.1038/s41576-023-00586-w

3. Rainford P. F., Occhipinti A., Wang B. et al. Knowledge preservation in the era of big science and AI: strategies for sustainable scientific research. Nature Communications 17, 4069 (2026). 10.1038/s41467-026-72667-3

4. Wratten L., Wilm A., Göke J. Reproducible, scalable, and shareable analysis pipelines with bioinformatics workflow managers. Nature Methods 18, 1161–1168 (2021). 10.1038/s41592-021-01254-9

5. Sandve G. K., Nekrutenko A., Taylor J. et al. Ten simple rules for reproducible computational research. PLoS Computational Biology 9, e1003285 (2013). 10.1371/journal.pcbi.1003285

6. Gao S., Fang A., Huang Y. et al. Empowering biomedical discovery with AI agents. Cell 187, 6125–6151 (2024). 10.1016/j.cell.2024.09.022

7. Boiko D. A., MacKnight R., Kline B. et al. Autonomous chemical research with large language models. Nature 624, 570–578 (2023). 10.1038/s41586-023-06792-0

8. Wang Z., Danek B., Yang Z. et al. Making large language models reliable data science programming copilots for biomedical research. Nature Biomedical Engineering 10, 1732–1746 (2026). 10.1038/s41551-025-01587-2

9. Huang K., Zhang S., Wang H. et al. Autonomous biomedical research with an artificial intelligence agent. Science 393, eadz4351 (2026). 10.1126/science.adz4351

10. Alber S., Chen B., Sun E. et al. CellVoyager: AI CompBio agent generates new insights by autonomously analyzing biological data. Nature Methods 23, 749–759 (2026). 10.1038/s41592-026-03029-6

11. Shao E., Wang Y., Qian Y. et al. SciSciGPT: advancing human-AI collaboration in the science of science. Nature Computational Science 6, 301–315 (2026). 10.1038/s43588-025-00906-6

12. Liu N. F., Lin K., Hewitt J. et al. Lost in the Middle: How Language Models Use Long Contexts. Transactions of the Association for Computational Linguistics 12, 157–173 (2024). 10.1162/tacl_a_00638

13. Heil B. J., Hoffman M. M., Markowetz F. et al. Reproducibility standards for machine learning in the life sciences. Nature Methods 18, 1132–1135 (2021). 10.1038/s41592-021-01256-7

14. Tam T. Y. C., Sivarajkumar S., Kapoor S. et al. A framework for human evaluation of large language models in healthcare derived from literature review. npj Digital Medicine 7, 258 (2024). 10.1038/s41746-024-01258-7

15. Alser M., Lawlor B., Abdill R. J. et al. Packaging and containerization of computational methods. Nature Protocols 19, 2529–2539 (2024). 10.1038/s41596-024-00986-0

16. Mitchener L., Laurent J. M., Tenmann B. et al. BixBench: a Comprehensive Benchmark for LLM-based Agents in Computational Biology. arXiv:2503.00096 (2025). 10.48550/arXiv.2503.00096

17. Agrawal M., Chen I. Y., Gulamali F. et al. The evaluation illusion of large language models in medicine. npj Digital Medicine 8, 600 (2025). 10.1038/s41746-025-01963-x

18. Broad Institute. inferCNV: Inferring CNV from Single-Cell RNA-Seq. Software version 1.26.0 (2026). https://github.com/broadinstitute/infercnv

19. Schmid K. T., Symeonidi A., Hlushchenko D. et al. Benchmarking scRNA-seq copy number variation callers. Nature Communications 16, 8777 (2025). 10.1038/s41467-025-62359-9

20. Tirosh I., Suva M. L. Cancer cell states: Lessons from ten years of single-cell RNA-sequencing of human tumors. Cancer Cell 42, 1497–1506 (2024). 10.1016/j.ccell.2024.08.005

21. Gavish A., Tyler M., Greenwald A. C. et al. Hallmarks of transcriptional intratumour heterogeneity across a thousand tumours. Nature 618, 598–606 (2023). 10.1038/s41586-023-06130-4

22. DeTomaso D., Yosef N. Hotspot identifies informative gene modules across modalities of single-cell genomics. Cell Systems 12, 446–456.e9 (2021). 10.1016/j.cels.2021.04.005

23. Gallifant J., Afshar M., Ameen S. et al. The TRIPOD-LLM reporting guideline for studies using large language models. Nature Medicine 31, 60–69 (2025). 10.1038/s41591-024-03425-5

24. Hao Y., Stuart T., Kowalski M. H. et al. Dictionary learning for integrative, multimodal and scalable single-cell analysis. Nature Biotechnology 42, 293–304 (2024). 10.1038/s41587-023-01767-y

25. McInnes L., Healy J., Melville J. UMAP: Uniform Manifold Approximation and Projection for Dimension Reduction. arXiv:1802.03426 (2018). 10.48550/arXiv.1802.03426

26. Liberzon A., Birger C., Thorvaldsdóttir H. et al. The Molecular Signatures Database (MSigDB) hallmark gene set collection. Cell Systems 1, 417–425 (2015). 10.1016/j.cels.2015.12.004

27. Ashburner M., Ball C. A., Blake J. A. et al. Gene Ontology: tool for the unification of biology. Nature Genetics 25, 25–29 (2000). 10.1038/75556

28. Benjamini Y., Hochberg Y. Controlling the false discovery rate: a practical and powerful approach to multiple testing. Journal of the Royal Statistical Society Series B 57, 289–300 (1995). 10.1111/j.2517-6161.1995.tb02031.x

