## supplementary materials for "Sustained human-AI collaboration on complex biomedical research projects with BioGPT"

### BioGPT Supplementary Materials

*Corresponding author. Email: doctor.wanghl@hrbmu.edu.cn


Materials and Methods   Supplementary Figures and Tables   References

This supplement describes BioGPT architecture, Specialist configuration, task execution, and file maintenance, and provides the settings and additional analyses of the BixBench evaluation, pilot records, and bladder cancer single-cell analysis parameters, stability checks, and source-file index.

**Contents**


Materials and Methods S1–S10
Supplementary Figures S1–S4
Supplementary Tables S1–S9
References 1–28

### Materials and Methods

#### S1 System implementation and version scope

BioGPT uses Specialists as execution units and organizes project goals, aims, task dependencies, analysis runs, and file provenance in Project Map HiRes. Research Workspace provides project organization and interaction, Task Studio supports local result refinement, Files provides file operations, and Specialist Hub supports configuration and reuse of analytical capabilities. These implementation descriptions apply to projects activated under MapCore; projects not yet migrated should not be assumed to use the same authoritative store. Component responsibilities are summarized in Table S1.

MapCore uses SQLAlchemy Core with PostgreSQL. Structured columns and JSONB store current entities and immutable revisions, while stable identifiers connect dependencies, runs, and artifacts. Entity changes, dependency updates, project changes, and command receipts commit in the same transaction. Project sequences follow commit order; durable receipts deduplicate repeated commands, and stale versions cannot overwrite concurrent edits. File bytes remain on disk rather than being embedded in conversations or large database fields.

The working branch inspected on 7 November 2026 was project-awareness, with HEAD 6ff0b4a67b9ed76f2422b4d9fbffb00acfd54054 and uncommitted modifications. This identifier locates the code baseline but does not capture the entire working tree or establish the version used for earlier analyses. SQLite is used for isolated tests, not as a production fallback for activated projects.

#### S2 Specialist context and environment

Specialist context combines identity and behavior settings, working rules, tool and environment descriptions, accumulated experience, and researcher preferences. Project Chat and Task Agents read AGENTS.md, SOUL.md, TOOLS.md, MEMORY.md, USER.md, and IDENTITY.md from the bound project instance. Missing files do not silently fall back to unrelated library configurations. Each Chat turn or new Task Agent invocation captures a bounded configuration snapshot; edits do not silently change an ongoing tool loop. Sources are summarized in Table S2.

The skill catalog combines instance-specific and enabled platform Skills, with instance entries taking priority for matching identifiers. It provides names, purposes, and readable locations rather than eagerly injecting every instruction body. Read tools return requested instructions and create successful-read receipts containing the skill identifier, content hash, and line range, linked to the applicable Chat, task, and run. Listing a Skill in a plan does not prove it was read or followed correctly, and a read receipt does not establish scientific validity.

Docker containers provide Python, R, command-line software, and dependencies. Project Task Agents use the environment of the bound Specialist instance, allowing installed dependencies to be reused within that instance. Reusable library configurations and project instances are maintained separately. Managed installation tools compare software inventories before and after changes, retain verifiable package facts, and update the managed section of TOOLS.md. Ordinary Chat does not repeatedly inventory every package. Changes do not automatically overwrite the shared Profile or original image.

The Gateway/Binding Engine binds a request to the correct project, Specialist, and session. The Session Engine manages conversation records, context compaction, and recovery information. The Runtime Engine executes tools and processes against a confirmed contract. Configuration files and skill instructions cannot expand the confirmed input/output scope. Project execution restricts writes to the current Run workspace and permitted environment, cache, and temporary locations; other tasks and historical results are not unrestricted writable areas. These boundaries do not constitute a comprehensive security evaluation of malicious code.

#### S3 Task Units and execution lifecycle

A Task Unit is a stable project object containing basic information, a Task Plan, Runs, and results. Basic information records its identity, number, name, owning Specialist, and result root. The Task Plan describes the current work, concrete input paths, and expected outputs, with optional planned Skills and code references. Researchers can edit it directly, and Specialists can save plans through planning tools. Saving a plan changes the task record without launching execution. Lifecycle and edition rules are summarized in Table S3.

Before first confirmation, dependencies change with input provenance. First confirmation freezes the baseline dependencies; later editions preserve them and add links derived from current inputs. Inputs are resolved to registered artifact identities and producing tasks where possible. Ambiguous or unavailable inputs are not guessed into valid dependencies. Canvas layout and dragging cards cannot alter these domain relationships.

When the researcher selects Run, the system freezes the confirmed plan, input revisions, result scope, and any applicable checkpoint into an execution contract. The Task Agent uses the corresponding Specialist configuration and project outline without directly inheriting Chat history or owning a Chat change cursor. Runs retain status, tool calls and results, checkpoints, timestamps, and failure reasons. Pauses take effect after acknowledgement at a safe tool boundary. Editing a paused task requires verification that its earlier execution has exited; the edited plan still requires a new launch.

Delivery editions, plan revisions, and Run numbers are separate. A retry alone does not create a new delivery edition; modifications to a finished task enter the next edition. Current file listings reflect actual artifacts linked to their producing plans and runs. Process exit, artifact verification, scientific conclusions, and researcher acceptance of aims are recorded separately. Neither an exit code nor an agent-authored success statement alone establishes completion of a research goal.

#### S4 Project state awareness and file provenance

The Project Change Log stores committed task creation, plan edits, execution-state changes, and verified artifact changes. Records include sequence numbers, event types, entity identities, actual before/after differences, and references to details. Internal heartbeats and credentials are not project changes supplied to agents. In current MapCore projects these records reside in the SQL project_changes table; the implementation should not be described as rebuilding all project state from a legacy events.jsonl file.

The Observer queries current Project Map HiRes to construct a bounded Project Map LowRes containing a task/dependency outline and the receiving Specialist’s Goal and Aims. A cursor keyed by project, Chat session, and context generation selects changes. Candidate updates include changes affecting owned or focused tasks and their directly linked tasks, recipient-specific changes, and project-wide changes. Log-only events are excluded from routine notices. Complete plans, revisions, runs, and artifacts remain queryable on demand instead of being injected in full every turn. Selection is deterministic code without another LLM request.

Current defaults are 40 changes per page, a 6,000-character notice budget, and a 12,000-character project-context budget. These are implementation defaults, not verified uniform settings for all historical experiments. The Observer freezes a pending batch at a consistent commit point. The Session retains context and acknowledges delivery in the same transaction before advancing the cursor. Notices remain available for replay if a model request fails or its reply is not durably committed. Reading the map or preparing a notice does not acknowledge delivery; delivery does not establish understanding, action, or human acceptance. Oversized change streams are paginated, and a fresh baseline handles retention gaps. No automatic log-pruning job is currently enabled.

The File Service maintains stable artifact identities, producing tasks and Runs, current locations, and availability. Managed moves, renames, trash operations, and publication use operation journals: scope and a SHA-256 manifest are fixed first, filesystem operations and destination verification follow, and locations and receipts then commit. Unknown outcomes require recovery checks rather than guessed repeated overwrites. Historical execution contracts preserve their original paths; current lookups resolve locations through stable identities and location records.

Filesystem watchers provide leads for external changes, followed by checks of existence, metadata, and content hashes where needed. Periodic reconciliation currently uses bounded batches, defaulting to at most 40 artifacts every 60 seconds. Missing files or content inconsistent with registered evidence mark that evidence unavailable and emit changes. The system cannot prevent all external applications from altering files or guarantee discovery of arbitrary move destinations. Managed publication and historical Runs preserve provenance, but an external overwrite without a prior snapshot does not guarantee recovery of old bytes. Relevant changes enter Specialist context and prompt review of analyses using old evidence, without automatically repeating downstream scientific work.

#### S5 Capability reuse and local result refinement

Specialist Hub manages reusable Profiles and supports conversational software configuration, Skill creation and updates, and saving operational experience as instructions. Project research uses an instance derived from that Profile with the appropriate files, goals, and task state. Instance changes do not automatically modify other projects. Publishing a new Specialist, replacing a library configuration, or synchronizing an instance from the library are separate operations.

Task Studio provides independent interaction around selected files, related code, and editing requests. Source research files and edited artifacts are stored separately, with edits written to the Studio directory for researcher review. Figure 4B shows an actual UMAP refinement session. It illustrates interaction rather than constituting an independent evaluation of aesthetics or end-to-end correctness.

#### S6 Settings and additional analyses of the BixBench held-out evaluation

BixBench[16] provides real data-analysis scenarios and questions that can be scored. The evaluation in the main text used the futurehouse/BixBench dataset (revision f8cc3bd). The held-out set was frozen on 13 November 2026, before any scored run, and comprises 31 questions from nine capsules: bix-7 (3 questions), bix-13 (3), bix-20 (4), bix-22 (5), bix-26 (2), bix-30 (2), bix-31 (3), bix-33 (2) and bix-54 (7). Capsules used during system development (bix-3, bix-51, and bix-49, which was used only for input checks) were not eligible. Before freezing, we searched the outputs of the executed reference notebook for the reference answer of every question: six questions whose answer could not be located were excluded (bix-13-q1, bix-13-q4, bix-26-q3, bix-30-q1, bix-30-q3, bix-31-q4), and bix-52 was dropped because five of its six reference answers could not be located. Reference notebooks were not given to any system.

Of the 31 questions, 18 require a numeric answer and are scored correct when the answer falls inside the reference interval. Thirteen are presented as four-option multiple-choice items made of the reference answer and three distractors, in an order that is fixed for each question, and are scored correct when the selected option matches the reference answer. The prompt requires every system to commit to a single answer and states that refusing, declaring the task blocked, or answering "cannot be determined" is scored incorrect; for multiple-choice items it also requires the option closest to the computed result to be copied verbatim. Answers are submitted as a final_answer.json file and scored by a script, which strips option-letter prefixes. A run that leaves no readable answer counts as incorrect. This round did not use BixBench open-answer grading or a multiple-choice format with a refusal option.

The four arms were Claude Code (CLI 2.1.287, model claude-opus-5-5); Codex CLI (0.172.0, model gpt-6.1-sol); BioGPT using claude-opus-5-5 through its Claude Code provider; and BioGPT using gpt-6.1-sol through its Codex provider. Reasoning effort was left at the default. All arms received the same core task prompt, the capsule files under an inputs/ directory (mounted read-only for the native agents), and the same pinned analysis container image, which has R, DESeq2 and other common analysis software preinstalled. The wall-time limit was 2,400 s per run. Native-agent containers were limited to 2 CPU cores and 60 GiB of memory. BioGPT ran in an isolated deployment with its source-first execution profile: each question was submitted as one Task whose plan declared the input directory and the required outputs (final_answer.json and report.md), the plan was confirmed automatically by the test harness, and delivered files were checked for integrity and declared format without model-based review. This round used a development build of BioGPT (working tree based on commit 1c68393).

Each question was run three times in each arm, each time in a fresh project directory, giving $31 \times 4 \times 3 = 372$ runs, completed on 27–28 November 2026. Failed model requests were not retried and counted as incorrect: three BioGPT runs ended this way (two with the Claude provider, one with the Codex provider), and one Codex CLI run left no readable answer. Input files were verified after every run and were unchanged in all of them. All 183 completed BioGPT runs passed delivery verification.

The primary outcome was run-level accuracy, with all 93 runs of an arm as the denominator. Confidence intervals for differences between arms came from a capsule-cluster bootstrap: the nine capsules were resampled with replacement 10,000 times (random seed 42), and the 2.5th and 97.5th percentiles of the differences were taken. The non-inferiority margin of −10 percentage points was fixed in the evaluation design before this round. Majority vote means at least two of three repetitions correct. Wall time runs from task submission to the terminal state of the run. Answer agreement between two arms counts the questions on which the most frequent answer over three repetitions is the same; numeric answers are compared at three significant digits and multiple-choice answers by the selected option. Of the 14 questions never answered correctly by any arm, the seven on which all four arms gave the same incorrect answer are bix-13-q3, bix-22-q2, bix-22-q3, bix-22-q4, bix-22-q6, bix-26-q4 and bix-31-q1; the four on which the two arms of each model agreed but the models differed are bix-20-q1, bix-20-q3, bix-20-q4 and bix-54-q7; the remaining three are bix-31-q2, bix-54-q3 and bix-54-q4.

Fig. S4 shows four additional analyses; values are listed in the order Claude Code, BioGPT + Claude, Codex CLI, BioGPT + Codex. (A) By question type: accuracy on numeric questions was 25.9% (14/54), 31.5% (17/54), 18.5% (10/54) and 16.7% (9/54); accuracy on multiple-choice questions was 64.1% (25/39), 59.0% (23/39), 64.1% (25/39) and 61.5% (24/39), against a chance level of 25%. (B) Token usage: usage of the native agents came from the CLI's own records; usage of BioGPT came from its performance traces, and the traces retained from this round cover 64 (Claude) and 63 (Codex) of the 93 runs, so comparisons use the matched question-and-repetition runs only. Median input tokens per run (including cache reads) were 40,600, 111,617, 85,467 and 162,885; median output tokens were 1,486, 3,305, 887 and 2,231. Cost for the Claude pair was expressed at list price (US$ per million tokens: input 4, cache write 8, cache read 0.2, output 20); this is an equivalent value, not money spent, and no list price was available for gpt-6.1-sol. (C) Answer stability: questions answered correctly in all three repetitions numbered 11, 12, 10 and 10; questions correct in one or two repetitions, 4, 2, 3 and 2; questions wrong three times with the same answer, 9, 12, 10 and 13; questions wrong three times with different answers, 7, 5, 8 and 6. (D) By analysis category: correct runs were 8/21, 8/21, 9/21 and 9/21 for genomic variant analysis (7 questions); 16/45, 15/45, 17/45 and 15/45 for transcriptomics and differential expression (15 questions); 6/6 in every arm for single-cell analysis (2 questions); and 9/21, 11/21, 3/21 and 3/21 for imaging (7 questions). Capsules within a category differed widely, for example 89–100% for bix-7 against 0–8% for bix-20. These breakdowns are descriptive; no confidence intervals were computed.

Two analyses have not been conducted: blinded review of analysis quality by domain experts unaware of system identity, and replay of archived code in an independent clean environment to test reproducibility. No expert score or replay rate is reported without completed observations. Before the formal evaluation, a pilot on three questions of bix-51 was used to test the evaluation workflow (Table S4). In the pilot, BioGPT and Codex attempted each question once and Claude Code did not run; timing, privileges and context were not matched, and the three questions come from one capsule. The pilot is therefore not used for any performance comparison and is not part of the analyses above. bix-51 was used during development and is not in the held-out set.

#### S7 Bladder data and single-cell preprocessing

Specimens for the bladder cancer case study were provided by the Cancer Hospital of Harbin Medical University (Harbin, China). Each patient who contributed specimens gave informed consent to participate in the study. Inputs were five 10x-format expression matrices containing 61,318 cells before filtering. TC denotes tumor center; TD5mm, TD10mm, and TD50mm denote sampling positions relative to TC; L denotes the lymph-node-related sample. Distances do not refer to the visible tumor boundary, and TD50mm is not assumed to be normal tissue. Available clinical material describes an invasive bladder cancer surgical case. Identifiable clinical material is excluded from this supplement.

Analysis started with processed expression matrices; these records do not establish that FASTQ alignment was rerun. The five source Cell Ranger reports identify GRCh38_Ensembl_Ensembl104. For de-identified data, email the corresponding author (doctor.wanghl@hrbmu.edu.cn). Researchers and Specialists used the project map to advance quality control, integration, annotation, candidate epithelial analysis, CNV inference, and program discovery. Recorded task links represent input provenance, not proof of correct scientific judgement at each step.

Quality control was performed separately by sample, retaining cells with nFeature_RNA≥300 and nCount_RNA≥500. Upper thresholds were the respective prefilter 99th percentiles. The mitochondrial-percentage ceiling was min(max(15, 1.5×the sample’s 90th percentile),25), using the integer thresholds retained in the records, and hemoglobin percentage was required to be ≤1%. Ribosomal percentage was summarized but not filtered. Actual thresholds and counts appear in Table S5; 57,187 cells were retained.[24]

Global processing used LogNormalize with scale.factor=10,000 and 2,000 vst variable features. Only variable features were scaled, with no covariate regression. Thirty principal components were computed, followed by Seurat v5 RPCAIntegration and neighbor construction using dimensions 1–30 of the integrated reduction. Louvain resolution was 0.8. UMAP used the same dimensions, 30 neighbors, cosine distance, min.dist=0.3, and seed 12345. T008 major annotations used the 28 clusters from T004, not the alternative integration in T005. Key parameters are in Table S6.

The 12,124 Epithelial/Tumor-labeled cells were extracted from the major annotation, renormalized on RNA, and processed with 2,000 variable features and 30 principal components. Neighbor construction and UMAP used dimensions 1–20. Resolutions 0.2–1.0 were examined; T025 subsequently used RNA_snn_res.1, yielding 17 subclusters interpreted using marker genes and expression-module scores. These are candidate-origin labels; some subclusters contain immune or stromal mixed signals and are not confirmed malignant epithelial populations. Existing records do not substitute for formal doublet, ambient-RNA, or pathological review.[24, 25]

#### S8 Full inferCNV analysis and dual-metric classification

Full inferCNV analysis included all 12,124 candidate epithelial cells and the original 100 non-epithelial references, rather than substituting an earlier 100-epithelial-cell pilot. References comprised 46 T/NK, 28 B/Plasma, 10 Fibroblast/Pericyte, 9 Myeloid, 3 Endothelial, 3 Mast, and 1 Cycling T/NK cells. These were selected from preliminary annotation, not independently validated diploid controls.[18]

The reused gene-order file contained 16,056 entries and was independently checked against GRCh38 GENCODE v38. Coordinates were not identical throughout, but all final analysis genes had same-chromosome overlap support. This restricted gene universe may omit other useful genes. inferCNV 1.26.0 and R 4.5.0 were used with cutoff=0.1, cluster_by_groups=TRUE, denoise=TRUE, HMM=FALSE, analysis_mode=samples, min_cells_per_gene=3, num_threads=1, window_length=101, sd_amplifier=1.5, and seed 20260920. The final matrix contained 8,314 autosomal genes and 12,224 cells.

Reported classification uses the T032 dual-metric procedure, not thresholds from earlier score definitions. For each cell, CNV deviation was the mean squared difference between final denoised values and neutral baseline 1 across all 8,314 genes. The score threshold was the 95th percentile among 100 references, computed with R type-7 quantiles: 0.000135809734123.

For each sample with sufficient observations, candidates were selected from the highest-scoring 5%, rounded upward, and required to exceed the reference score threshold. At least three valid candidates and 20 observation cells were required. Their mean gene-level CNV profile defined a sample template. Template members used leave-one-out profiles; other cells used the full template. Pearson correlation was calculated against the applicable template, and the reference-cell correlation distribution defined its 95th-percentile threshold. Non-finite correlations from constant reference profiles were excluded from quantile calculation.

Cells strictly above both thresholds were labeled putatively malignant; those strictly below both were labeled putatively benign. Discordant, equal-threshold, or non-finite cases were uncertain. Sample-wise dual-metric distributions and classifications are shown in Fig. S1; counts and correlation thresholds are reported in Table S7. Sensitivity analysis held candidate templates fixed and crossed the 90th, 95th, and 99th percentiles for each metric, giving nine combinations. This is exploratory classification, not a diagnostic classifier trained on validated labels. In-sample reference calibration does not establish external specificity, and RNA inference, mixed lineages, and the small reference set remain limitations.

#### S9 Hotspot module discovery and scoring

Hotspot [22] used raw RNA counts from all 4,962 epithelial cells classified as putatively malignant in T032. We excluded blacklisted genes and tested 17,251 genes detected in at least ten cells. Scanpy total-count normalization, log1p transformation, and scaling preceded PCA. The DANB model used all-gene UMI totals before filtering. We used ten principal components, 30 unweighted neighbors, default approximate neighbor search, and seed 42. Neighbors reflect similarity in gene expression.

We ranked genes with autocorrelation FDR $< 0.05$ by Z score and calculated local correlations for the top 500. With min_gene_threshold=15, core_only=TRUE, and fdr_threshold=0.05, create_modules assigned 416 genes to 13 modules and left 84 unassigned. Figure 6H shows the original matrix and clustering order with a color range of $\pm 12$.

For Fig. S2, we matched each cell’s native Hotspot scores to its existing UMAP coordinates. All panels share one embedding and a color scale capped at −2 and 2.

#### S10 Hotspot parameter sensitivity, sample comparisons, and functional enrichment

Sensitivity settings were 20PC/30 neighbors, 10PC/15 neighbors, and 10PC/50 neighbors. Modules were aligned by best gene-set Jaccard, not by numeric identifiers across runs (Fig. S3). Within-sample graphs using all available cells and $k=\min(30,n-1)$ were also examined for local correlation support. With 34 cells, the L graph approaches complete connectivity. Strong sample structure and mixed lineages constrain interpretation.

Scores were standardized using the mean and sample standard deviation across all 4,962 cells before calculating sampling-group means. The five means were not standardized again. $\eta^2$ is the cell-count-weighted between-group sum of squares divided by total cell-score sum of squares, calculated from native scores. It describes association with sample labels in the analyzed cells, not a patient-level effect or spatial causal relationship, and is not a test of a continuous distance gradient.

Enrichment uses the corrected T037/native_module_enrichment analysis. Frozen MSigDB 2026.1.Hs Hallmark and GO Biological Process sets were retained. Mapping and deduplicating tested features produced 17,246 gene symbols. Intersecting these with each library’s mappable universe gave backgrounds of 3,712 Hallmark and 12,017 GO BP genes. Sets with 5–2,000 background genes were retained. Duplicate symbols were counted once within a module.[26, 27]

One-sided hypergeometric tests calculated the probability of the observed or greater overlap, retaining zero-overlap tests. Fold enrichment was the module hit proportion divided by the background hit proportion. Primary significance used BH FDR$<0.05$ jointly across all 13 modules and both libraries, totaling 87,919 tests. Smaller within-module or within-library adjustments did not replace this global result. Figure 6J uses corrected HS1 enrichment rather than the earlier analysis with 274 significant associations. Overlapping genes, raw P values, FDR values, and mapping audits were retained.[28]

No verified independent patient replication is available, so cells are not treated as independent patients for between-group significance tests. Site differences and program findings are exploratory. CNV labels and coexpression modules require additional pathology, DNA, decontamination, or independent-sample validation. Figure 6C illustrates sampling and is not a measured histopathological boundary. Table S9 indexes analysis sources. For data requests, see S7.

### Supplementary Figures

#### Fig. S1 CNV classification by sample

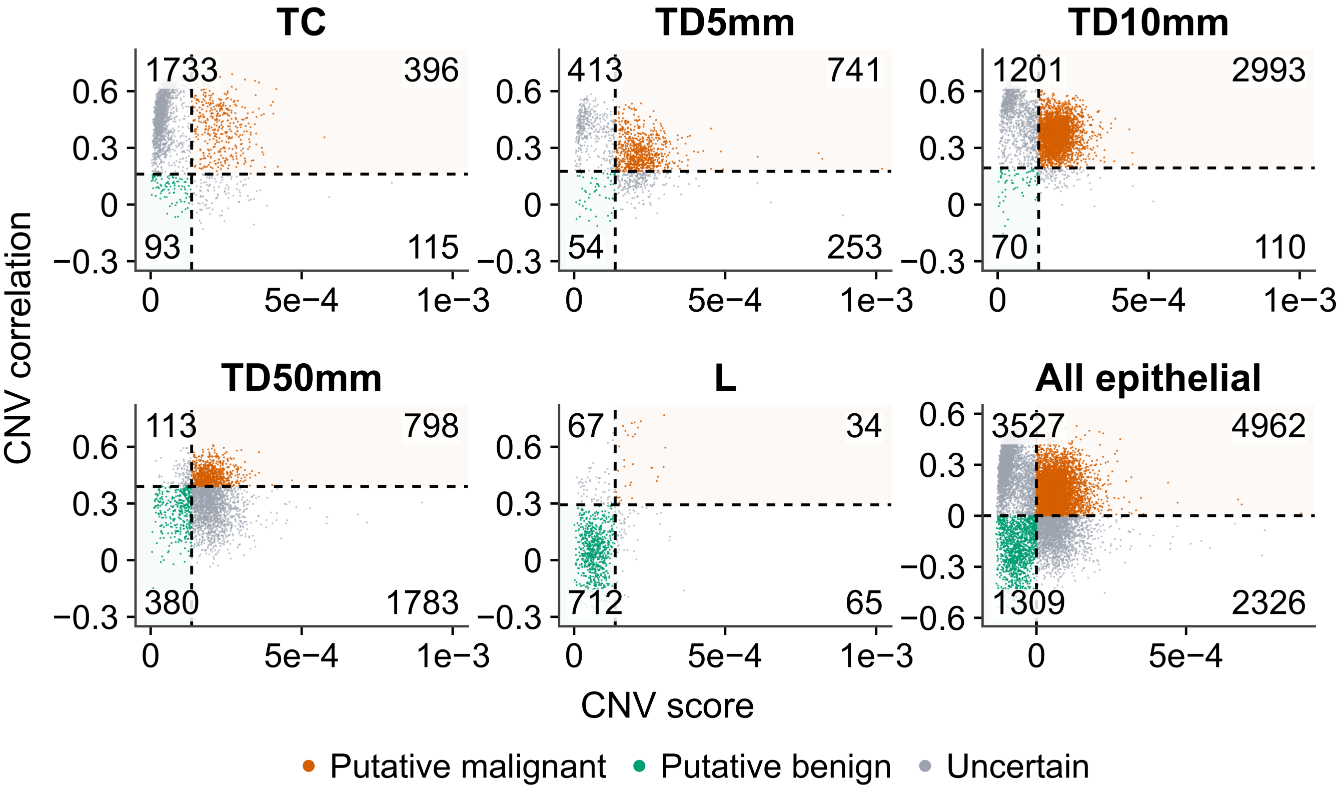


**Fig. S1. Sample-wise CNV classification of epithelial-origin cells.** The five sample-specific panels show CNV deviation scores and template correlations; dashed lines indicate the applicable thresholds. The lower-right panel combines all samples after subtracting the applicable thresholds from each metric. Orange, green, and gray denote putative malignant, putative benign, and uncertain cells, respectively. Numbers indicate cell counts in each quadrant.

### Fig. S2 Hotspot module scores

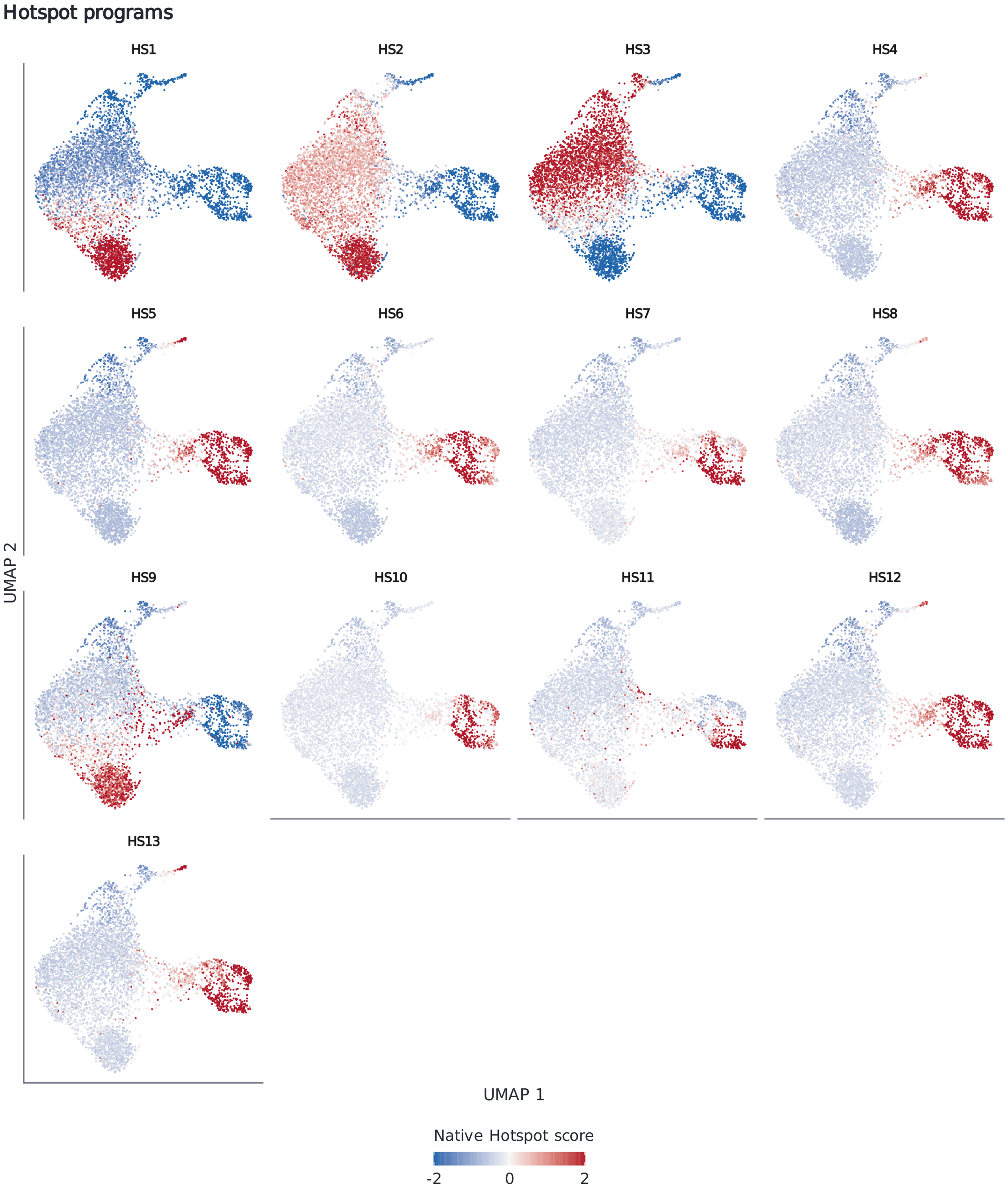


Fig. S2. Hotspot module scores in putatively malignant epithelial cells. Each panel shows one module (HS1–HS13) on the same UMAP embedding. Each point represents one cell. Blue to red indicates increasing scores.

### Fig. S3  Hotspot parameter sensitivity

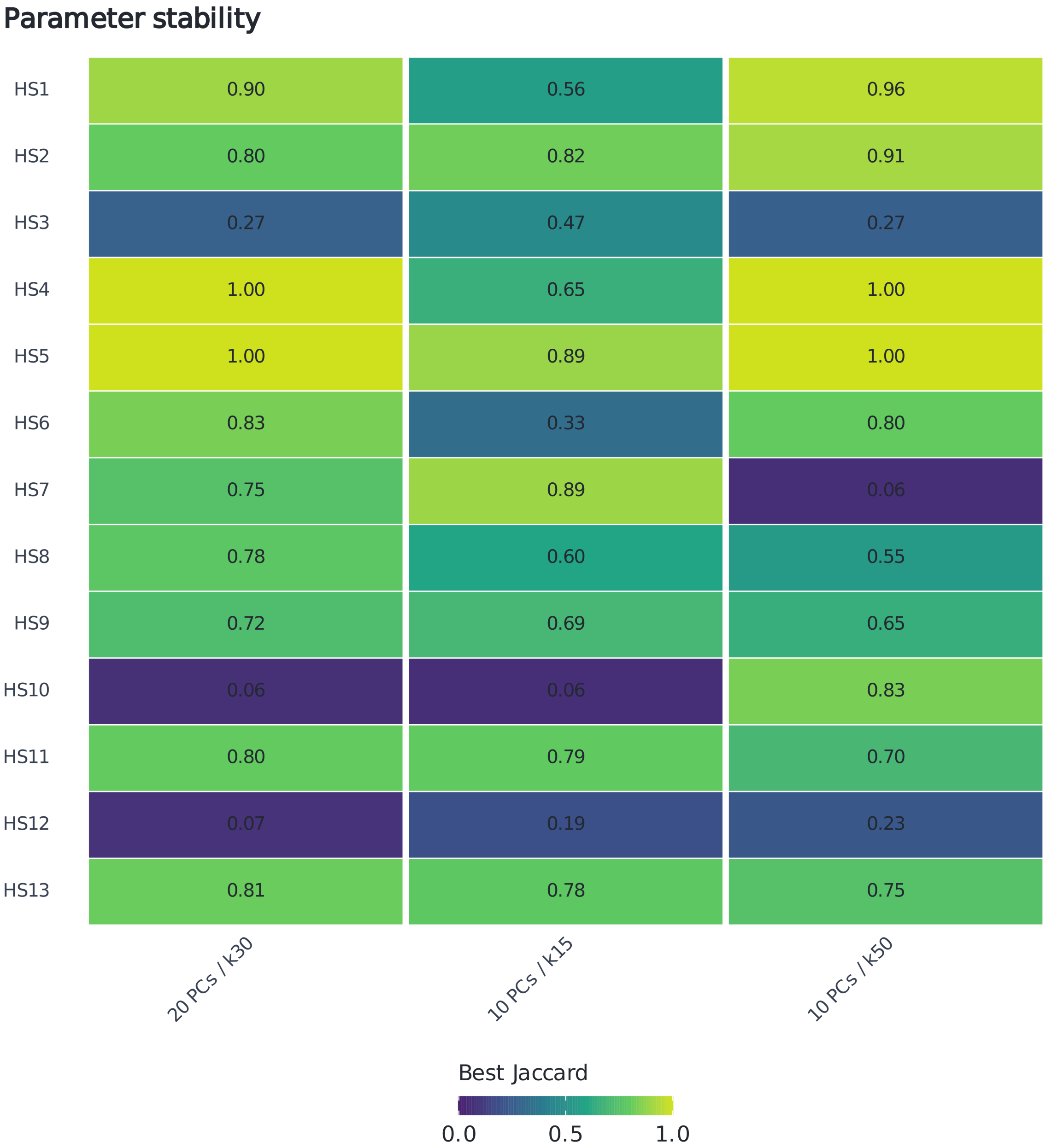


Fig. S3. Sensitivity of Hotspot modules to parameter changes. The main analysis used ten principal components and 30 neighbors. Columns change the number of components or neighbors. Values indicate the best gene-set Jaccard for each main module against the corresponding sensitivity analysis. Modules are aligned by gene sets, not numeric labels. This assesses parameter stability, not independent biological validation.

#### Fig. S4 Supplementary BixBench analyses

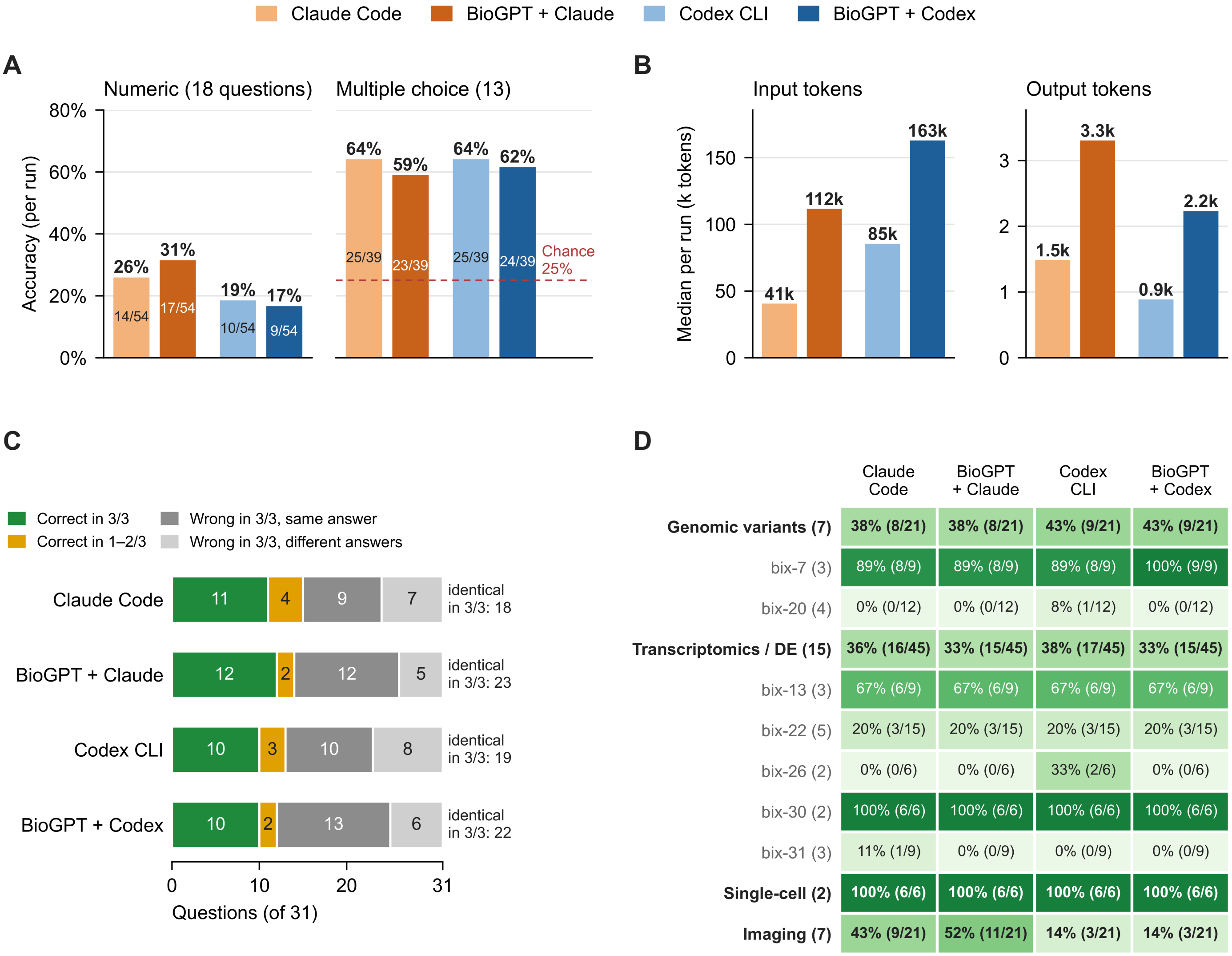



**D**

| | Claude Code | BioGPT + Claude | Codex CLI | BioGPT + Codex |
| --- | --- | --- | --- | --- |
| **Genomic variants (7)** | **38% (8/21)** | **38% (8/21)** | **43% (9/21)** | **43% (9/21)** |
| bix-7 (3) | 89% (8/9) | 89% (8/9) | 89% (8/9) | 100% (9/9) |
| bix-20 (4) | 0% (0/12) | 0% (0/12) | 8% (1/12) | 0% (0/12) |
| **Transcriptomics / DE (15)** | **36% (16/45)** | **33% (15/45)** | **38% (17/45)** | **33% (15/45)** |
| bix-13 (3) | 67% (6/9) | 67% (6/9) | 67% (6/9) | 67% (6/9) |
| bix-22 (5) | 20% (3/15) | 20% (3/15) | 20% (3/15) | 20% (3/15) |
| bix-26 (2) | 0% (0/6) | 0% (0/6) | 33% (2/6) | 0% (0/6) |
| bix-30 (2) | 100% (6/6) | 100% (6/6) | 100% (6/6) | 100% (6/6) |
| bix-31 (3) | 11% (1/9) | 0% (0/9) | 0% (0/9) | 0% (0/9) |
| **Single-cell (2)** | **100% (6/6)** | **100% (6/6)** | **100% (6/6)** | **100% (6/6)** |
| **Imaging (7)** | **43% (9/21)** | **52% (11/21)** | **14% (3/21)** | **14% (3/21)** |

Fig. S4. Additional analyses of the BixBench held-out evaluation. Colours denote the four arms as in the key. (A) Run-level accuracy for numeric questions (18 questions; answer inside the reference interval) and multiple-choice questions (13 questions; four options, no refusal option); the dashed line marks chance (25%). (B) Median input tokens (including cache reads) and output tokens per run on matched question-and-repetition runs (Claude pair, 64 runs; Codex pair, 63 runs). (C) Questions classified by the outcome of their three repetitions; the number on the right is the count of questions with an identical answer in all three repetitions. (D) Run-level accuracy (correct runs over runs) by BixBench analysis category; lighter rows show the capsules within a category, and numbers in brackets after a name are questions. DE, differential expression.

### Supplementary Tables

Table S1. System components and responsibilities

| Component | Primary responsibility |
| --- | --- |
| Specialist System | Identity, skill catalog, tools, and execution environment |
| Gateway / Binding | Bind project, Specialist, Chat session, and request |
| Session Engine | Conversation state, compaction, and durable context delivery |
| Runtime Engine | Tools, processes, and recovery against a confirmed contract |
| MapCore HiRes | Shared authority for goals, tasks, revisions, runs, and artifacts |
| Project Awareness | Committed changes, Chat cursors, and compact context |
| File Service | Filesystem verification, locations, provenance, and recoverable operations |
| Frontend | Map, cards, and histories projected from the same project records |

Table S2. Sources of Specialist context

| Source | Information | Loading method |
| --- | --- | --- |
| IDENTITY.md | Identity and role | Instance configuration snapshot |
| SOUL.md | Behavior and role constraints | Instance configuration snapshot |
| AGENTS.md | Working rules and conventions | Instance configuration snapshot |
| TOOLS.md | Verified software, versions, and paths | Managed updates and configuration snapshot |
| MEMORY.md / USER.md | Accumulated experience and preferences | Instance configuration snapshot |
| Skill catalog | Skill names, purposes, and locations | Catalog included in context |
| SKILL.md | Analysis procedures and cautions | Read on demand with receipts |
| LowRes and change notice | Project outline, goals, and relevant changes | Provided dynamically to project Chat |
| Confirmed Plan and Run | Execution scope and recovery state | Loaded by Task Agent at execution |

Configuration sources do not grant execution authority; the confirmed task and runtime boundaries still determine scope. Task Agents do not inherit Chat history or Chat cursors.

Table S3. Task Unit lifecycle and edition rules

| Situation | System behavior |
| --- | --- |
| Save or edit Plan | Update current plan without launching analysis |
| First confirmation and launch | Freeze inputs, plan, and output scope; retain baseline dependencies |
| Pause and resume | Acknowledge at a safe boundary; retain tool history and recovery information |
| Retry the same plan | Create or continue the applicable Run without automatically changing edition |
| Edit a finished task | Enter the next delivery edition; retain historical contracts and artifacts |
| Completion review | Distinguish execution, artifact verification, conclusions, and aim acceptance |

Table S4. Raw outcomes of the three-question BixBench pilot

| System | Item | Submitted answer | Match | Time s | Status |
| --- | --- | --- | --- | --- | --- |
| BioGPT | q1 | 1 | No | 143.91 | Submitted |
| BioGPT | q2 | 111.812459925 | Yes | 298.15 | Submitted |
| BioGPT | q3 | 0.00249954406872 | Yes | 107.02 | Submitted |
| Codex | q1 | 0.395215885537 | Yes | 154.70 | Submitted |
| Codex | q2 | No answer | No | 621.75 | Timed out |
| Codex | q3 | 0.00249954406877 | Yes | 193.02 | Submitted |
| Claude Code | q1 | — | N/A | — | Not run |
| Claude Code | q2 | — | N/A | — | Not run |
| Claude Code | q3 | — | N/A | — | Not run |

All questions are from bix-51, with one attempt per system and question. Inclusive reference intervals: q1 [0.38, 0.4]; q2 [111.8, 111.82]; q3 [0.0024, 0.0026]. Timing and wall-clock budgets differ and cannot support speed rankings. Not run does not mean incorrect.

Table S5. Sample-wise quality-control thresholds and cell counts

| Sample | Before QC | Retained | Max genes | Max UMI | Max mito % |
| --- | --- | --- | --- | --- | --- |
| TC | 9,243 | 8,207 | 9266 | 96633 | 25 |
| TD5mm | 11,017 | 10,059 | 8193 | 63822 | 21 |
| TD10mm | 13,251 | 12,279 | 7821 | 59773 | 25 |
| TD50mm | 14,000 | 13,141 | 6928 | 46012 | 15 |
| L | 13,807 | 13,501 | 7770 | 47711 | 15 |

Common lower thresholds are 300 genes and 500 UMIs, with hemoglobin percentage≤1%; ribosomal percentage was not filtered. Of 61,318 cells, 57,187 were retained. Values are from T003 records.

Table S6. Key single-cell and CNV analysis parameters

| Step | Setting |
| --- | --- |
| Global normalization | Seurat LogNormalize; scale.factor 10,000 |
| Variable genes and PCA | vst 2,000 genes; 30 PCs; seed 12345 |
| Sample integration | RPCAIntegration; dimensions 1–30 |
| Neighbors and clustering | k 20; SNN prune 1/15; Louvain resolution 0.8 |
| Global UMAP | 30 neighbors; cosine; min.dist 0.3; seed 12345 |
| Epithelial reclustering | RNA; neighbor and UMAP dimensions 1–20; resolution 1 used downstream |
| inferCNV input | 12,124 observation cells and 100 references |
| inferCNV settings | cutoff 0.1; denoise TRUE; HMM FALSE; window 101 |
| inferCNV execution | 1 thread; sd_amplifier 1.5; seed 20260920 |

Table S7. CNV classification of all candidate epithelial cells

| Sample | Total | Putative malignant | Putative benign | Uncertain | Correlation threshold |
| --- | --- | --- | --- | --- | --- |
| TC | 2,337 | 396 | 93 | 1,848 | 0.161369 |
| TD5mm | 1,461 | 741 | 54 | 666 | 0.175839 |
| TD10mm | 4,374 | 2,993 | 70 | 1,311 | 0.193936 |
| TD50mm | 3,074 | 798 | 380 | 1,896 | 0.390230 |
| L | 878 | 34 | 712 | 132 | 0.292906 |
| Total | 12,124 | 4,962 | 1,309 | 5,853 | — |

Both thresholds use the 95th percentile of references. The common mean-squared-deviation threshold is 0.000135809734123; correlation thresholds depend on the sample template. Categories are exploratory.

Table S8. Recorded software and data versions

| Resource | Version | Recorded use |
|---|---|---|
| R | 4.5.0 | Full inferCNV logs |
| Seurat | 5.5.0 | T037 R export session |
| inferCNV | 1.26.0 | Full CNV inference |
| Python | 3.11.15 | Hotspot environment |
| Hotspot / Scanpy | 1.1.3 / 1.11.5 | Coexpression and neighbors |
| AnnData | 0.12.19 | Hotspot data object |
| MSigDB | 2026.1.Hs | Hallmark and GO BP gene sets |
| Reference genome label | GRCh38_<br>Ensembl_Ensembl104 | Source Cell Ranger reports |

Different tasks may use different environments. Later inventories are not extrapolated to all earlier tasks; each task’s runtime and original sessionInfo remain authoritative.

Table S9. Analysis sources supporting main-text results

| Result or purpose | Producing task | Retained source files or records |
|---|---|---|
| QC and global integration | T003 / T004 | qc_filter_thresholds.csv; default_workflow_parameters.csv |
| Major types and epithelial subclusters | T008 / T024 / T025 | Annotated Seurat objects; clustering_parameters.csv; subcluster annotations and marker tables |
| Full CNV inference | T022 full_epithelial | parameters.json; final_coverage.csv; genome_validation.json; final inferCNV object |
| Dual-metric classification, sensitivity, and Fig. S1 | T032 | cnv_per_epithelial_cell.csv; thresholds.csv; threshold_sensitivity_summary.csv; FigS6Fcnv_quadrants (1).pdf |
| Hotspot module scores and Fig. S2 | T037 | fixed_umap.csv, native_module_scores.csv, 02_fixed_UMAP_scores.pdf |
| Hotspot and Fig. S3 | T037 | native_module_scores.csv; parameter_stability_best.csv; all_tested_gene_statistics.csv |
| Module variation by location | T037 module_location_variation | figure_legend.md; source tables for sample means and $\eta^2$ |
| Corrected enrichment | T037 native_module_enrichment | ORA_all_tests.csv; ORA_global_significant.csv; module_mapping_coverage.csv |
| Actual pilot | BixBench 20261012 | REPORT.txt; real_comparison_results.csv; manifest.json; question trajectories and receipts |

Task IDs index analysis steps within this case. Each task stores files under tables, scripts, objects, or figures. BioGPT code is available on GitHub. Access to other case files is pending. For sequencing data requests, see S7.

### References


1. Ghareeb A. E., Chang B., Mitchener L. et al. A multi-agent system for automating scientific discovery. Nature 655, 497–505 (2026). https://doi.org/10.1038/s41586-026-10652-y

2. Heumos L., Schaar A. C., Lance C. et al. Best practices for single-cell analysis across modalities. Nature Reviews Genetics 24, 550–572 (2023). https://doi.org/10.1038/s41576-023-00586-w

3. Rainford P. F., Occhipinti A., Wang B. et al. Knowledge preservation in the era of big science and AI: strategies for sustainable scientific research. Nature Communications 17, 4069 (2026). https://doi.org/10.1038/s41467-026-72667-3

4. Wratten L., Wilm A., Göke J. Reproducible, scalable, and shareable analysis pipelines with bioinformatics workflow managers. Nature Methods 18, 1161–1168 (2021). https://doi.org/10.1038/s41592-021-01254-9

5. Sandve G. K., Nekrutenko A., Taylor J. et al. Ten simple rules for reproducible computational research. PLoS Computational Biology 9, e1003285 (2013). https://doi.org/10.1371/journal.pcbi.1003285

6. Gao S., Fang A., Huang Y. et al. Empowering biomedical discovery with AI agents. Cell 187, 6125–6151 (2024). https://doi.org/10.1016/j.cell.2024.09.022

7. Boiko D. A., MacKnight R., Kline B. et al. Autonomous chemical research with large language models. Nature 624, 570–578 (2023). https://doi.org/10.1038/s41586-023-06792-0

8. Wang Z., Danek B., Yang Z. et al. Making large language models reliable data science programming copilots for biomedical research. Nature Biomedical Engineering 10, 1732–1746 (2026). https://doi.org/10.1038/s41551-025-01587-2

9. Huang K., Zhang S., Wang H. et al. Autonomous biomedical research with an artificial intelligence agent. Science 393, eadz4351 (2026). https://doi.org/10.1126/science.adz4351

10. Alber S., Chen B., Sun E. et al. CellVoyager: AI CompBio agent generates new insights by autonomously analyzing biological data. Nature Methods 23, 749–759 (2026). https://doi.org/10.1038/s41592-026-03029-6

11. Shao E., Wang Y., Qian Y. et al. SciSciGPT: advancing human-AI collaboration in the science of science. Nature Computational Science 6, 301–315 (2026). https://doi.org/10.1038/s43588-025-00906-6

12. Liu N. F., Lin K., Hewitt J. et al. Lost in the Middle: How Language Models Use Long Contexts. Transactions of the Association for Computational Linguistics 12, 157–173 (2024). https://doi.org/10.1162/tacl_a_00638

13. Heil B. J., Hoffman M. M., Markowetz F. et al. Reproducibility standards for machine learning in the life sciences. Nature Methods 18, 1132–1135 (2021). https://doi.org/10.1038/s41592-021-01256-7

14. Tam T. Y. C., Sivarajkumar S., Kapoor S. et al. A framework for human evaluation of large language models in healthcare derived from literature review. npj Digital Medicine 7, 258 (2024). https://doi.org/10.1038/s41746-024-01258-7

15. Alser M., Lawlor B., Abdill R. J. et al. Packaging and containerization of computational methods. Nature Protocols 19, 2529–2539 (2024). https://doi.org/10.1038/s41596-024-00986-0

16. Mitchener L., Laurent J. M., Tenmann B. et al. BixBench: a Comprehensive Benchmark for LLM-based Agents in Computational Biology. arXiv:2503.00096 (2025). https://doi.org/10.48550/arXiv.2503.00096

17. Agrawal M., Chen I. Y., Gulamali F. et al. The evaluation illusion of large language models in medicine. npj Digital Medicine 8, 600 (2025). https://doi.org/10.1038/s41746-025-01963-x

18. Broad Institute. inferCNV: Inferring CNV from Single-Cell RNA-Seq. Software version 1.26.0 (2026). https://github.com/broadinstitute/infercnv

19. Schmid K. T., Symeonidi A., Hlushchenko D. et al. Benchmarking scRNA-seq copy number variation callers. Nature Communications 16, 8777 (2025). https://doi.org/10.1038/s41467-025-62359-9

20. Tirosh I., Suva M. L. Cancer cell states: Lessons from ten years of single-cell RNA-sequencing of human tumors. Cancer Cell 42, 1497–1506 (2024). https://doi.org/10.1016/j.ccell.2024.08.005

21. Gavish A., Tyler M., Greenwald A. C. et al. Hallmarks of transcriptional intratumour heterogeneity across a thousand tumours. Nature 618, 598–606 (2023). https://doi.org/10.1038/s41586-023-06130-4

22. DeTomaso D., Yosef N. Hotspot identifies informative gene modules across modalities of single-cell genomics. Cell Systems 12, 446–456.e9 (2021). https://doi.org/10.1016/j.cels.2021.04.005

23. Gallifant J., Afshar M., Ameen S. et al. The TRIPOD-LLM reporting guideline for studies using large language models. Nature Medicine 31, 60–69 (2025). https://doi.org/10.1038/s41591-024-03425-5

24. Hao Y., Stuart T., Kowalski M. H. et al. Dictionary learning for integrative, multimodal and scalable single-cell analysis. Nature Biotechnology 42, 293–304 (2024). https://doi.org/10.1038/s41587-023-01767-y

25. McInnes L., Healy J., Melville J. UMAP: Uniform Manifold Approximation and Projection for Dimension Reduction. arXiv:1802.03426 (2018). https://doi.org/10.48550/arXiv.1802.03426

26. Liberzon A., Birger C., Thorvaldsdóttir H. et al. The Molecular Signatures Database (MSigDB) hallmark gene set collection. Cell Systems 1, 417–425 (2015). https://doi.org/10.1016/j.cels.2015.12.004

27. Ashburner M., Ball C. A., Blake J. A. et al. Gene Ontology: tool for the unification of biology. Nature Genetics 25, 25–29 (2000). https://doi.org/10.1038/75556

28. Benjamini Y., Hochberg Y. Controlling the false discovery rate: a practical and powerful approach to multiple testing. Journal of the Royal Statistical Society Series B 57, 289–300 (1995). https://doi.org/10.1111/j.2517-6161.1995.tb02031.x
